# Longitudinal cell-free DNA sequencing reveals persistent platinum mutational signatures in normal cells after chemotherapy and evidence of APOBEC mutagenesis

**DOI:** 10.64898/2026.12.10.772671

**Authors:** Gustav Alexander Poulsgaard, Abby Kurniawati Sucipto, Mathilde Diekema, Amanda Frydendahl, Ludvig Renbo Olsen, Mads Heilskov Rasmussen, Søren Besenbacher, Britt Elmedal Laursen, Deirdre Cronin-Fenton, Radhakrishnan Sabarinathan, Claus Lindbjerg Andersen, Jakob Skou Pedersen

## Abstract

**Background:** Genotoxic chemotherapies such as 5-fluorouracil (5-FU) and oxaliplatin act through DNA damage, yet their mutational consequences in normal tissues remain little studied, and in vivo evidence remains limited to small, invasively sampled cohorts. Cell-free DNA (cfDNA) in cancer patients comprises both circulating tumor DNA (ctDNA) and cfDNA derived from normal, predominantly hematopoietic, cells, offering a noninvasive route to studying chemotherapy-induced mutagenesis in both compartments over time. Here, we investigated whether such mutational processes can be characterized directly from longitudinal plasma cfDNA.

**Methods:** We analyzed mismatches from 1,230 plasma cfDNA whole-genome sequences (28X median coverage) collected before surgery, during adjuvant chemotherapy, and over three years of follow-up from 144 stage III colorectal cancer patients, 88% of whom received adjuvant chemotherapy (5-FU with or without oxaliplatin). Paired-read consensus calling (Pairbase), patient-specific germline subtraction, and strict quality filtering reduced the mismatch rate 71-fold, yielding high-confidence mismatch profiles for mutational signature extraction. Mixed-effects models tested associations between signature activity and chemotherapy exposure, ctDNA fraction, their interaction, age, and sex. Time-series analyses compared therapy-exposed and therapy-naive patients over follow-up, using ctDNA-negative samples from relapse-free patients to isolate the normal-cell compartment.

**Results:** In ctDNA, chemotherapy exposure was associated with enrichment of the 5-FU signature SBS17b and the platinum-associated double-base signature DBS5, both scaling with ctDNA fraction in therapy-exposed samples only (interaction q = 1.1 × 10^−8^). In normal cell-derived cfDNA, chemotherapy exposure was associated with platinum-associated substitutions (SBS35 and DBS5-like CT>AM doublets) that remained elevated 30-36 months after surgery, more than two years after therapy. Unexpectedly, chemotherapy exposure was also associated with APOBEC-related signatures (SBS2 and DBS11-like; q < 3 × 10^−6^) independently of ctDNA fraction, detectable 12–24 months after surgery in a subset of patients.

**Conclusions:** Chemotherapy-associated mutational processes can be captured noninvasively and in vivo from plasma cfDNA, in both tumor and normal cells, using standard whole-genome sequencing data. Platinum-associated signatures persist for years in normal cells after therapy, and chemotherapy may additionally trigger APOBEC activity. These findings broaden our understanding of how chemotherapy shapes normal cell genomes and identify a treatment-dependent background relevant to interpreting mutation-based liquid biopsies.

## Introduction

Human cells continually acquire DNA lesions arising from endogenous sources, such as reactive oxygen species, and from exogenous exposures, including chemotherapy ^1,2^. If left unrepaired, these lesions can persist and cause somatic mutations during DNA replication ^2,3^. In contrast to somatic mutations, which reflect the combined processes of DNA damage and repair, DNA lesions are direct biomarkers of genotoxic exposure. Repair mechanisms clear DNA damage and maintain a daily steady-state of about 10,000–100,000 lesions per cell (3.6–36 mismatches per megabase [mm/Mb]) during homeostasis ^1,4,5^. These numbers are expected to rise in periods of perturbed homeostasis, such as oxidative stress or chemotherapy ^6–8^.

In early life, somatic mutations accumulate at a rate of roughly 1–2 mutations per cell division ^9,10^. In adult hematopoietic stem cells (HSCs), the rate is around 20 mutations per year, resulting in 1,400 mutations (0.5 mutations per megabase) by age 70 ^9,11–13^. While most mutations have no phenotypic consequences, only a few driver mutations are sufficient to initiate malignant transformation ^14^. Environmental exposures can further accelerate mutation rates, including genotoxic chemotherapy, which acts as a potent mutagen in cancer cells ^15^. In some therapy-exposed cancer survivors, therapy-induced mutations were found in secondary cancers ^16^ and in normal cultured cells ^17,18^. The extent to which genotoxic chemotherapy induces mutations in normal hematopoietic stem cells remains poorly understood.

Quantifying whether chemotherapy induces mutations in normal hematopoietic stem cells requires detecting mutations that arise in individual cells shortly after exposure. In bulk samples, these variants will be subclonal and present at frequencies far below the intrinsic error rate of standard whole-genome sequencing (∼0.1%), rendering conventional variant calling ineffective ^19,20^. This contrasts with calling somatic mutations in cancer, where clonal expansions have increased the frequency of early mutations to levels at which they can be called individually. Instead, we propose to capture low-frequency mutational processes by aggregating their contributions to fragment-level mismatches, thereby accounting for the combined burden of DNA lesions and mutations across sampled cells. This approach, however, depends critically on suppressing sequencing errors that otherwise dominate mismatch profiles.

Plasma cell-free DNA (cfDNA) offers a minimally invasive window into mutational processes active *in vivo*. cfDNA primarily derives from apoptotic and necrotic cells, enabling real-time monitoring of cell death and DNA damage across multiple tissues. In healthy individuals, most cfDNA originates from hematopoietic cells, with smaller contributions from other tissues ^21,22^. In cancer patients, cfDNA is a dynamic mixture of DNA released from normal cells, primarily hematopoietic cells, and tumor cells. Samples collected during chemotherapy may contain cfDNA with therapy-induced DNA lesions, which can persist for more than a year ^2^. After the end of therapy, cfDNA likely contains both therapy-induced lesions and replication-fixed mutations in tumor and hematopoietic stem cells. This makes cfDNA an attractive substrate for assessing therapy-associated mutagenesis. In patients who are cured and remain relapse-free, end-of-therapy plasma samples contain DNA released exclusively from normal cells.

cfDNA fragments carry both the unrepaired lesions present at the moment of cell death and the additional lesions that accumulate afterward due to DNA-damaging agents in the circulation. The total lesion burden of cfDNA from healthy controls has been estimated at 57 lesions per megabase ^23^.

Cell-free DNA is well-suited for paired-end sequencing (2 x 150 bp), as forward and reverse reads overlap the relatively short fragments (median 167 bp). Restricting analysis to concordant bases passing read mapping and germline filters will remove most sequencing errors, enabling sensitive detection of mutational processes otherwise hidden by sequencing noise ^24–26^.

Tools such as MisMatchFinder and machine learning approaches trained on low-coverage cfDNA mutation profiles have been developed primarily to detect ctDNA and distinguish cancer patients from healthy individuals ^26–28^. Because our aim was to characterize chemotherapy-induced mutagenesis in both tumor- and normal cell-derived cfDNA, we instead developed an approach using deeper, patient-specific sequencing to resolve mutational processes across the full cfDNA pool, independent of tumor content.

Here, we analyze 1,230 whole-genome-sequenced cfDNA samples from 144 colorectal cancer (CRC) patients, collected before surgery, during adjuvant chemotherapy, and over three years of follow-up. By integrating paired-end consensus calling, stringent quality control, and mixed-effects modeling of mismatch spectra, we infer chemotherapy-associated mutational processes in both tumor-derived cfDNA (ctDNA) and normal cell-derived cfDNA. Specifically, we found that the 5-FU signature (SBS17b) and the double-base platinum signature (DBS5) were associated with ctDNA. In normal cell-derived cfDNA, therapy exposure was associated with platinum-related substitutions (SBS35, CT>AM) and with APOBEC signatures (SBS2, DBS1). Time-series analysis further revealed that this approach can capture mutational dynamics, as shown by the persistence of platinum-associated mismatches in normal cell-derived cfDNA for more than two years after chemotherapy.

## Results

### Study population and sampling overview

Here, we reanalyzed previously reported plasma WGS data from 144 stage III CRC patients who underwent surgical tumor removal ^29^. The patients received standard-of-care treatment and surveillance for recurrence in accordance with Danish clinical guidelines. Adjuvant chemotherapy (5-FU monotherapy and oxaliplatin) was received by 88% of patients. The 3-year cumulative relapse incidence was 25% (n = 36) (**Fig. 1a**). Adjuvant-treated and relapse-free patients constituted 68% (n = 98) of the cohort.

**Figure 1.**
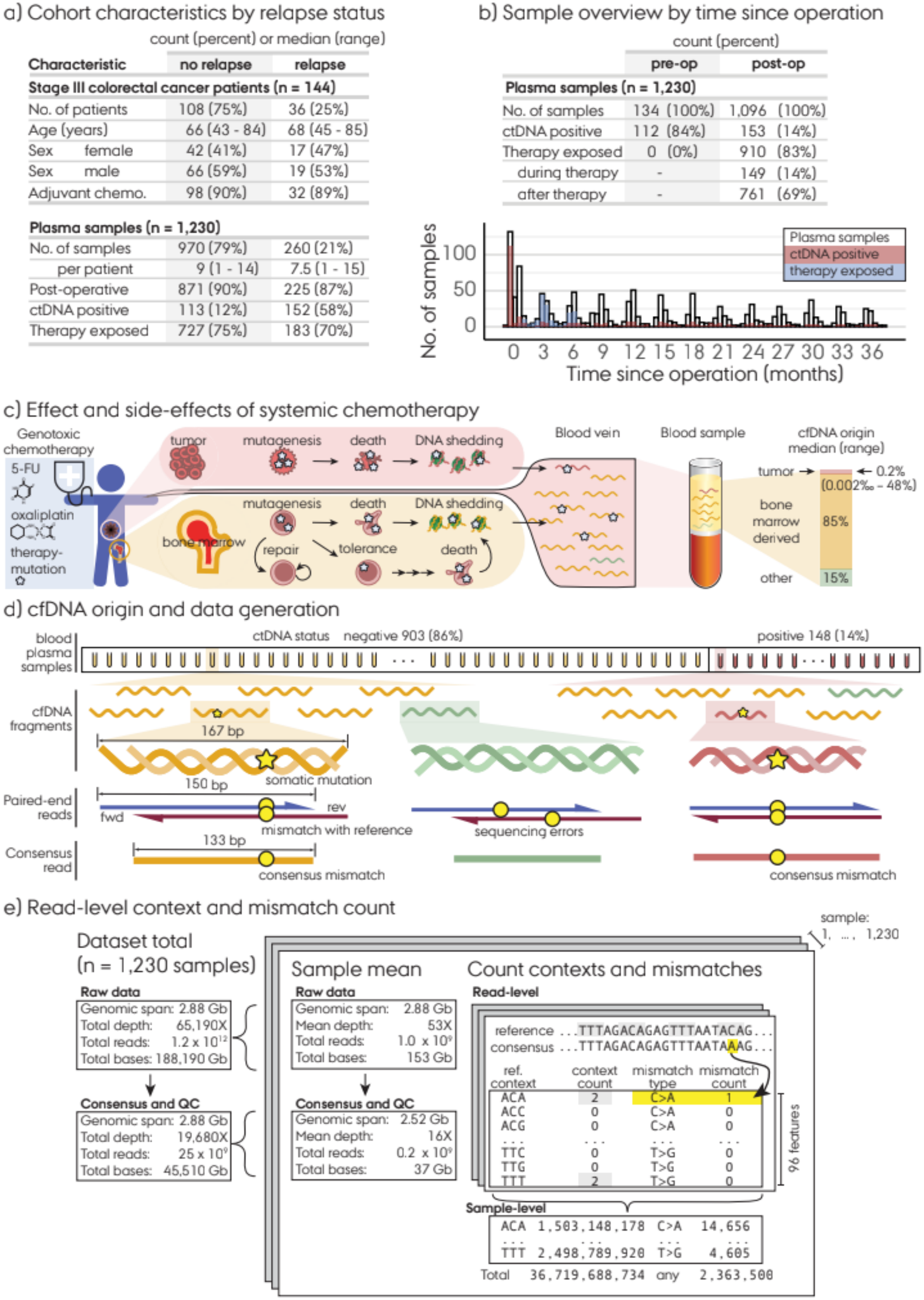
Sampling and data generation. (**a**) Cohort overview. Characteristics of CRC patients and healthy controls. (**b**) Sample overview. Histogram depicting the number of samples drawn at different time points throughout the study period, aligned to the time since operation in months. (**c**) Effect and side-effects of systemic chemotherapy. From left to right, a schematic overview of systemic adjuvant chemotherapy administration, therapy-induced mutations in tumor cells and hematopoietic stem cells in the bone marrow, DNA shedding to the bloodstream, blood sample with plasma fraction containing cfDNA, and cfDNA origin. (**d**) cfDNA origin and data generation. From top to bottom, a schematic overview of available ctDNA-negative and -positive plasma samples, their cfDNA fragments, paired-end reads partly overlapping the cfDNA fragments, and consensus calling within read-pair overlaps. **(e)** Read-level context and mismatch count. Statistics of total genomic span/territory, read depth, the number of reads, and total read bases in the whole dataset and a selected sample. The statistics are provided for whole-genome, subsequent downsampling, and quality controls. Consensus mismatch counts and consensus base counts are summarised by trinucleotide context. 5-FU: 5-fluorouracil, cfDNA: cell-free DNA, CRC: colorectal cancer, ctDNA: circulating tumor DNA, QC: quality control.

A total of 1,230 plasma samples were collected longitudinally, with 11% (n = 134) before operation and 89% (n = 1,096) after, yielding a mean of 8.5 plasma samples per patient (**Fig. S1**). Post-operative samples were collected 1 month after the operation and every 3 months for up to 3 years (**Fig. 1b**). A large fraction of samples (83%; n = 910) were collected during or after adjuvant chemotherapy. Previously, we detected circulating cell-free tumor DNA in 84% (n = 112) of pre-operative samples and 14% (n = 153) post-operative samples ^29^. When present in post-operative samples, the ctDNA fraction was often low (median ctDNA fraction: 0.2%; **Fig. S2**). The dominant non-tumor cfDNA is considered mostly of hematopoietic origin (**Fig. 1c**).

### Overlapping read pairs enable robust cfDNA mismatch analysis

The intrinsic error rate of standard Illumina paired-end 2x150 bp sequencing complicates the detection of low-allele-frequency variants. However, due to the short length of cfDNA fragments (median∼167 bp), the reads of most proper read pairs are fully or partially overlapping. Errors can be suppressed by collapsing overlapping reads to produce consensus bases, defined as positions where both reads agree (**Fig. 1d**). Conversely, discordant bases where reads disagree represent low-confidence bases likely a result of sequencing errors. These were removed from the analysis. Applying this consensus approach reduced the data size fourfold, from 188 trillion sequenced bases to 46 trillion high-confidence bases (**Fig. 1e**), while also reducing the mismatch rate fourfold, from approximately 4,602 to 1,175 mismatches per megabase (mm/Mb; **Fig. S3, Fig. S4**).

### Genomic filters produce high-confidence sets of mismatches

The remaining mismatches represent technical noise from misaligned reads, fragment-level DNA lesions, somatic and tumor mutations, and germline variation. Some lesions may be converted into consensus mismatches during the initial PCR step in library amplification ^29^. An individual of European ancestry carries around 4 million germline variants, with one-third homozygous and two-thirds heterozygous ^30^. Consequently, we expect to sample 2.67 million SNP-derived mismatches per genome-equivalent, corresponding to a mismatch rate of 0.09% (900 mm/Mb). It was therefore crucial to employ a patient-specific approach to subtract germline-derived mismatches from the analysis. For each patient, we called germline variants from combined buffy coat and plasma samples (**Fig. 2a**), resulting in high read depth and SNP-detection power, yielding, on average, 4,091,910 SNPs and INDELs, which were used as patient-specific germline filters. Removal of the germline variants resulted in a 13-fold reduction in the mismatch rate (from 868 to 67 mm/Mb), accompanied by a drop in mean sample-level variant allele frequency from 42% to 7%, corresponding to the lowest positive frequency given singleton mismatches and a mean sample depth of 14X after consensus filtering (**Fig. S3, Fig. S4**).

**Figure 2.**
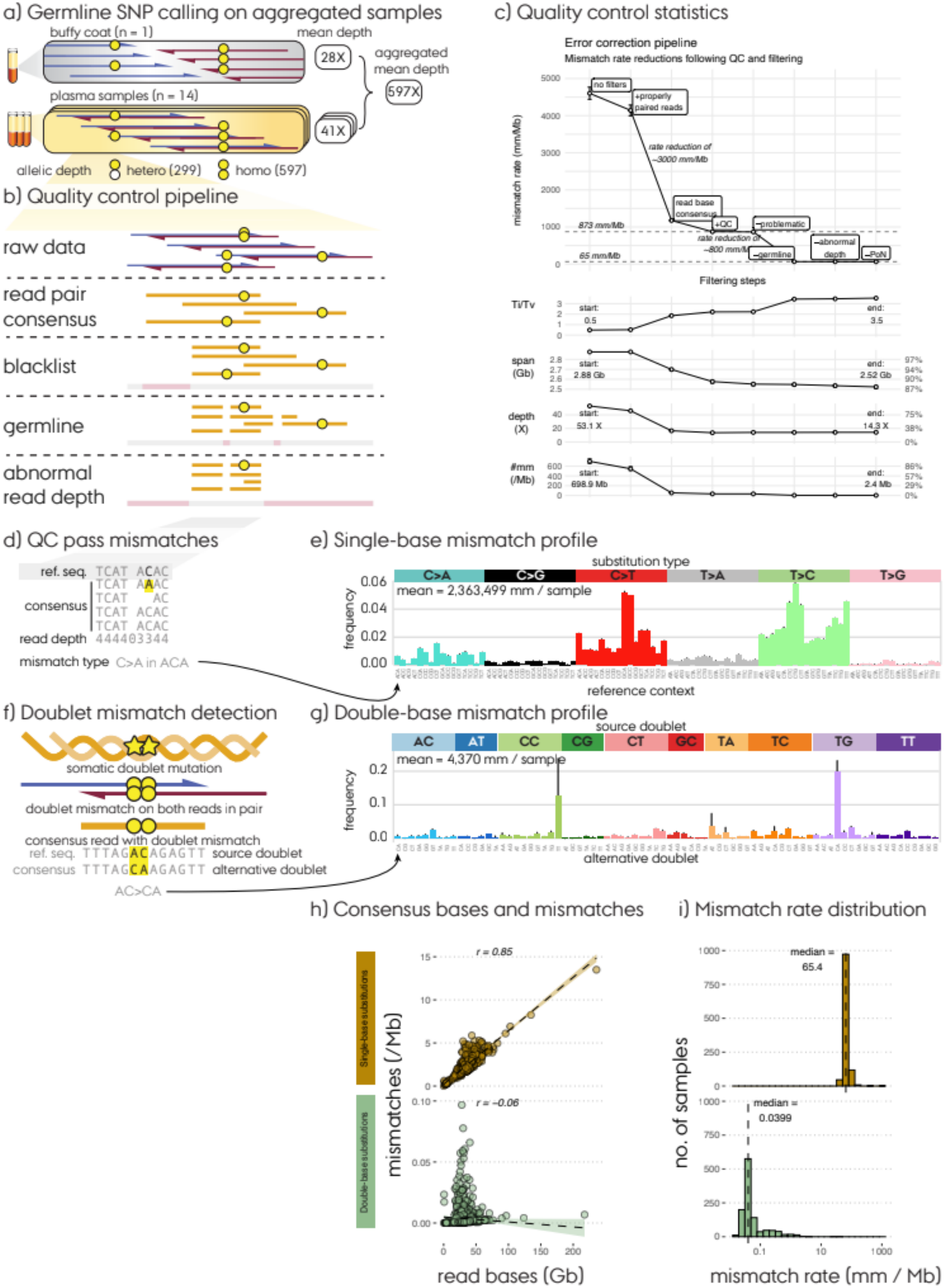
Quality control yields high-confidence mismatch rates. (**a**) Germline SNP calling on aggregated samples. (**b**) Quality control pipeline. Schematic overview of data filtering. (**c**) Quality control statistics. Intermediate filtering statistics from 50 samples. QC represents filters excluding reads with duplicates, supplementary alignments, mapping quality less than 60, more than two mismatches per read, clipping, or indels. (**d**) QC pass mismatches. Example of mismatched nucleotide sequence in trinucleotide context. (**e**) Single-base substitution profile of mismatch type frequencies across 96 mutation types given their trinucleotide contexts. (**f**) Double-base mismatch detection. (**g**) Double-base substitution profile of mismatch type frequencies across 78 dinucleotide contexts. (**h**) Consensus bases and mismatches. Scatter plot of consensus read bases (x-axis) and consensus mismatches (y-axis) for single- and double-base mismatches. (**i**) Mismatch rate distribution. Distribution of single- and double-base mismatch rates. QC: quality control, PoN: Panel of Normals, Ti: transitions, Tv: transversions.

The combined filtering of germline variants, strict read and base-level quality filtering, exclusion of genomic regions with common mapping issues (see Methods) reduced the overall consensus mismatch rate by 18-fold (from 1,175 to 65.4 mm/Mb; **Fig. 2b-c; Fig. S3**) with the double-base substitution (DBS) mismatch rate reduced by 92-fold (from 13.6 to 0.148 mm/Mb; **Fig. S4**). Additionally, the mismatch profile shifted from transversion-dominated (Ti/Tv = 0.5) to transition-dominated (Ti/Tv = 3.5; **Fig. 2c**; **Fig. S3**). Consistent with the Ti/Tv shift, the final mismatch type spectra diverged modestly from the raw data in both single-base substitution (SBS; cosine similarity = 0.60) and DBS (cosine similarity = 0.49; **Fig. S3**). Further, it aligned with the expected transition-transversion ratio for somatic mutations ^31,32^, supporting that our approach effectively suppressed errors and yielded a high-confidence mismatch dataset.

Overall, our approach reduced the mismatch rate by 71-fold, from raw data (4,602 mm/Mb) to the high-confidence mismatch dataset (65 mm/Mb). In agreement with our cohort of older colorectal cancer patients, most of whom were chemotherapy-treated, our observed mean cfDNA mismatch rate (65 mm/Mb) was higher than the previously reported healthy donor cfDNA lesion rate (57 lesions/Mb) ^23^

### Chemotherapy-treated patients show enrichment of mismatches

After error suppression, we computed the mean mismatch rate per patient and compared group-level differences across relapse and treatment status (**Fig. 3a**). Mismatch rates varied considerably between patients in both SBS and DBS types. Among relapse-free patients, DBS rates were higher in treated patients (0.133 mm/Mb, 95%CI: 0.079–0.186) than in untreated patients (0.065 mm/Mb, 95%CI: 0.031–0.099; t-test, p = 0.032), whereas SBS rates did not differ consistently between treatment groups.

**Figure 3.**
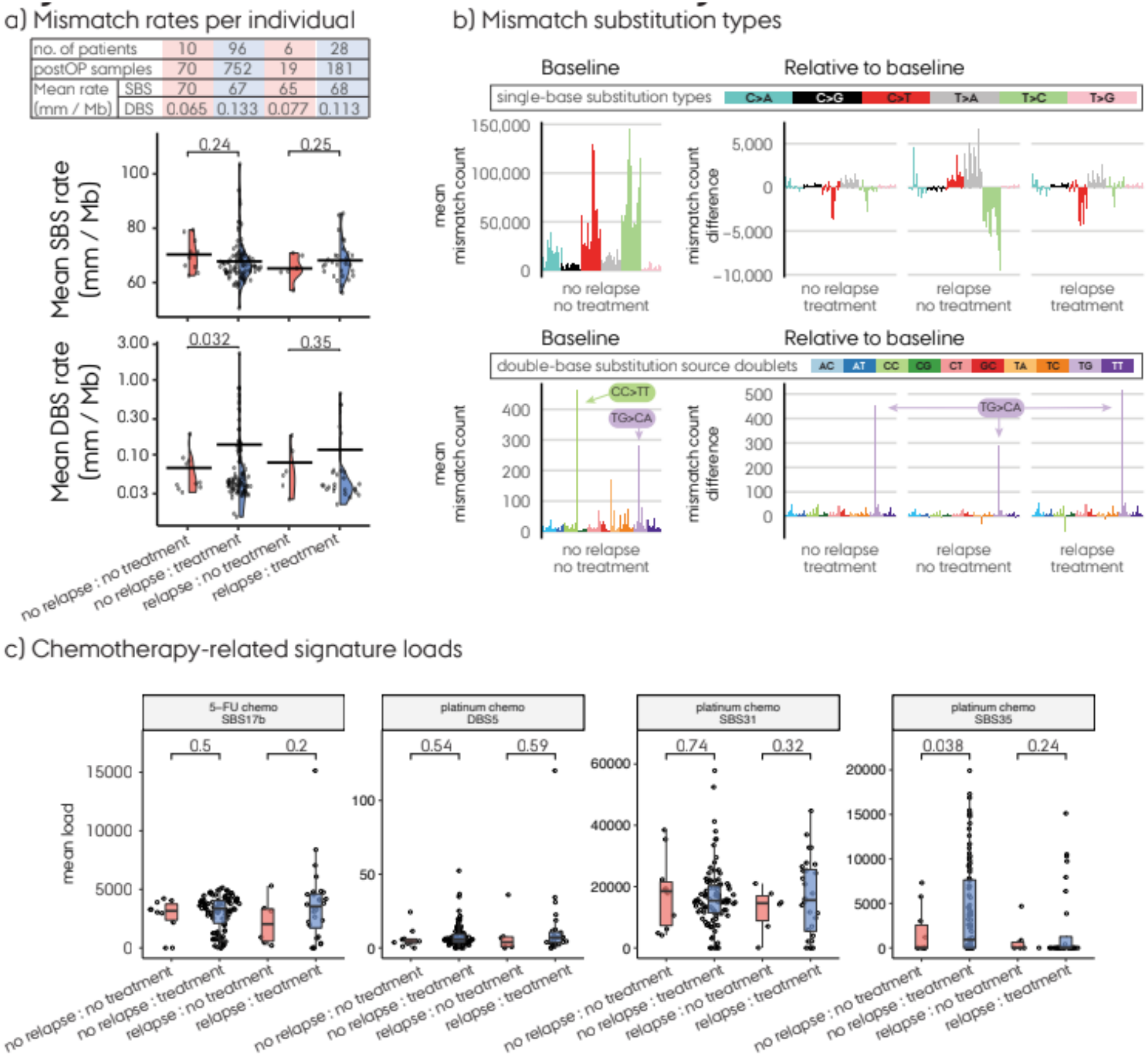
Patient-level mismatch rates. (**a**) Distribution of mismatch rates per individual (dots) stratified by relapse status and treatment status and summarised mean. Differences in the mismatch rate between groups were evaluated with the two-sample Welch’s t-test. (**b**) Single- (top) and double-base (bottom) substitution profiles of the mean mismatch counts across treatment-naive non-relapsed patients (baseline; left) and mismatch count differences from each group to the baseline. (**c**) Chemotherapy-related signature loads between patient groups. Differences in the mismatch count between groups were evaluated with the two-sample Welch’s t-test.

To explore mismatch patterns associated with treatment, we calculated the mean mismatch count per substitution type in non-relapsed therapy-naive patients and used this as a reference for descriptive comparison (**Fig. 3b**). Relative to this reference, all T>A substitution types showed higher counts across all three groups, whereas several T>C types showed lower counts. These deviations were most pronounced in relapsed therapy-naive patients. In addition, TG>CA (double base substitution) counts were higher than the reference in all groups, with the largest shifts in therapy-treated patients. The consistent direction across groups suggests treatment- and relapse-associated mismatch patterns, motivating additional analysis.

To relate these patterns to known chemotherapy-associated mutational processes, we extracted mutational signatures (**Additional file 2-5**) and compared signature-attributed mismatch counts between therapy-exposed and therapy-naive patients (**Fig. 3c**). Based on prior literature, we pre-selected four signatures linked to treatment, namely SBS17b (5-fluorouracil) and DBS5, SBS31, and SBS35 (oxaliplatin). Although none of the signatures increased robustly in group comparisons, SBS35 alone showed a modest elevation (4029 mm, 95%CI: 3051–5108 vs 1731 mm, 95%CI: 241–3463; t-test, p = 0.038) in non-relapsed, therapy-exposed patients.

### Chemotherapy and APOBEC mutational signatures associated with therapy exposure

To evaluate whether chemotherapy exposure could explain variation in signature-attributed mutation counts across samples and quantify chemotherapy’s effects on tumor- and normal cell-derived cfDNA, we fitted linear mixed-effects models. Briefly, for each signature, we evaluated whether the attributed mutations were significantly associated with chemotherapy exposure, ctDNA fraction, age, and sex.

Several mutational signatures related to 5-FU and oxaliplatin were associated with chemotherapy exposure, including SBS17b and DBS5, with weaker associations observed for the SBS signatures of platinum; SBS31 and SBS35 (**Fig. 4a**). SBS17b was associated with ctDNA fraction (beta = 9,684; BH-adjusted p-value (q) = 2.7e-2) and therapy exposure (beta = 431; q = 8.5e-3), with the strongest effect observed for their interaction, captured by an interaction term (beta = 32,214; q = 1.1e-8). Similarly, the platinum signature DBS5 was strongly associated with the interaction between ctDNA fraction and treatment (beta = 308; q = 5.3e-16). In contrast, SBS31 and SBS35 were not associated with ctDNA fraction or the ctDNA-therapy interaction, but were modestly associated with therapy exposure alone (SBS31: beta = 3,108; q = 2.8e-2; SBS35: beta = 1,581; q = 6.3e-2), suggesting these signals were not driven by ctDNA. A simple linear regression further supported a ctDNA-dependent therapy effect by showing that the ctDNA fraction was strongly correlated with SBS17b (slope = 42,400 mismatches per tumor genome; p = 6.5e10-19) and DBS5 (slope = 371 mismatches per tumor genome; p = 1.2e-21) in therapy-exposed samples only (**Fig. 4b**).

**Figure 4.**
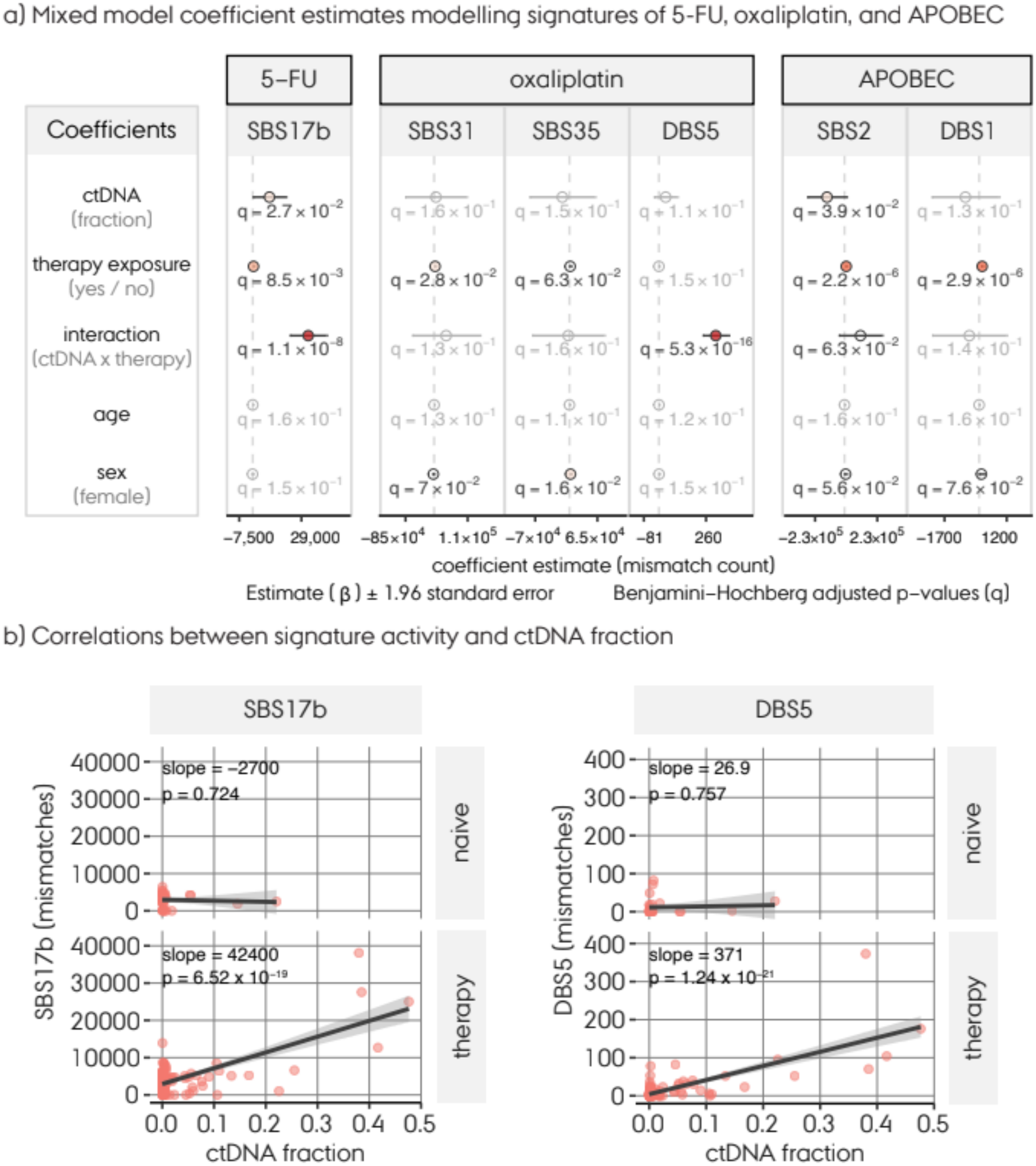
Mutational signatures correlate with therapy exposure. (**a**) Mixed-effects model coefficient estimates modeling signatures of 5-FU, oxaliplatin, and APOBEC. Benjamini-Hochberg-adjusted p-values (q-values) are reported under the coefficient estimate and 95% confidence interval lines. (**b**) Correlations between signature activity and ctDNA fraction for signatures SBS17b (left) and DBS5 (right) in naive samples (top) and therapy-exposed samples (bottom). Slope, uncertainty, and p-values from simple linear regression.

Previously, studies have shown that the 5-FU-associated signature SBS17b is enriched in extended nucleotide contexts surrounding the central trinucleotide, including ACTTA ^33^, WWWCTT ^34^, AACTT ^35^, and AAAACTT ^36^. To capture this signal with a higher expected signal-to-noise, we quantified mismatches in 11-bp contexts and extracted those matching the SBS17b-associated hotspot motif identified in our earlier work ^36^. Using the same modeling setup as above, we found that mismatches within this extended motif increased with therapy exposure (beta = 541; p = 4.5e-3) and with the interaction between therapy exposure and ctDNA fraction (beta = 18,500; p = 2.8e-3) (**Fig. S7**). Restricting the analysis to known hotspot contexts did not result in a clearly stronger statistical association. Nevertheless, findings recapitulated the same overall pattern of associations, providing additional support for the primary analysis.

Chemotherapy exposure was further associated with increased activity of several additional signatures (SBS1, SBS2, SBS5, SBS12, SBS22b, SBS42, SBS44, SBS46, DBS1, DBS2, and DBS-F; **Fig. S5**), spanning clock-like, APOBEC-related, microsatellite instability-related, and other less characterized processes. DBS1 reflects UV-associated mutagenesis, implausible in cfDNA from patients without skin cancer. We attribute this signal to APOBEC activity, based on its correlation with APOBEC-associated signature SBS2 (Spearman’s Rho = 0.7; **Fig. S6**), its high similarity to the APOBEC-associated signature DBS11 (cosine similarity = 0.90), driven by CC>TT substitutions, and the absence of DBS11 from our signature fitting reference set. SBS2 (beta = 12,930; q = 2.2e-6) and DBS1 (beta = 140; q = 2.9e-6) showed the strongest associations with therapy exposure among all signature models not driven by ctDNA fraction (**Fig. 4a; Fig. S5**).

While age showed no detectable increases in signature activity, female sex displayed modest trends of increased activity of SBS2 (beta = 8,781; q = 5.6e-2), DBS1 (beta = 104; q = 7.6e-2), SBSBlood (beta = 488; q = 3.1e-02), and SBS35 (beta = 2,314; q = 1.6e-02).

### Temporal enrichment of chemotherapy-associated and APOBEC-related signatures

To assess whether mutational signature activities changed over time, we examined temporal patterns across the three-year follow-up period. For each six-monthly interval after surgery, we calculated the mean signature-attributed mismatch count per sample and compared it between the chemotherapy-exposed and naive groups.

Consistent with the mixed-effects models, SBS17b counts were higher in therapy-exposed ctDNA-positive samples across aggregated time points (mean difference = 1531 mm, 95%CI: 254–2809, p = 0.019, Welch’s t-test) and at 18 months after operation (**Fig. 5a; Source Data File**). No such difference was observed in ctDNA-negative samples.

**Figure 5.**
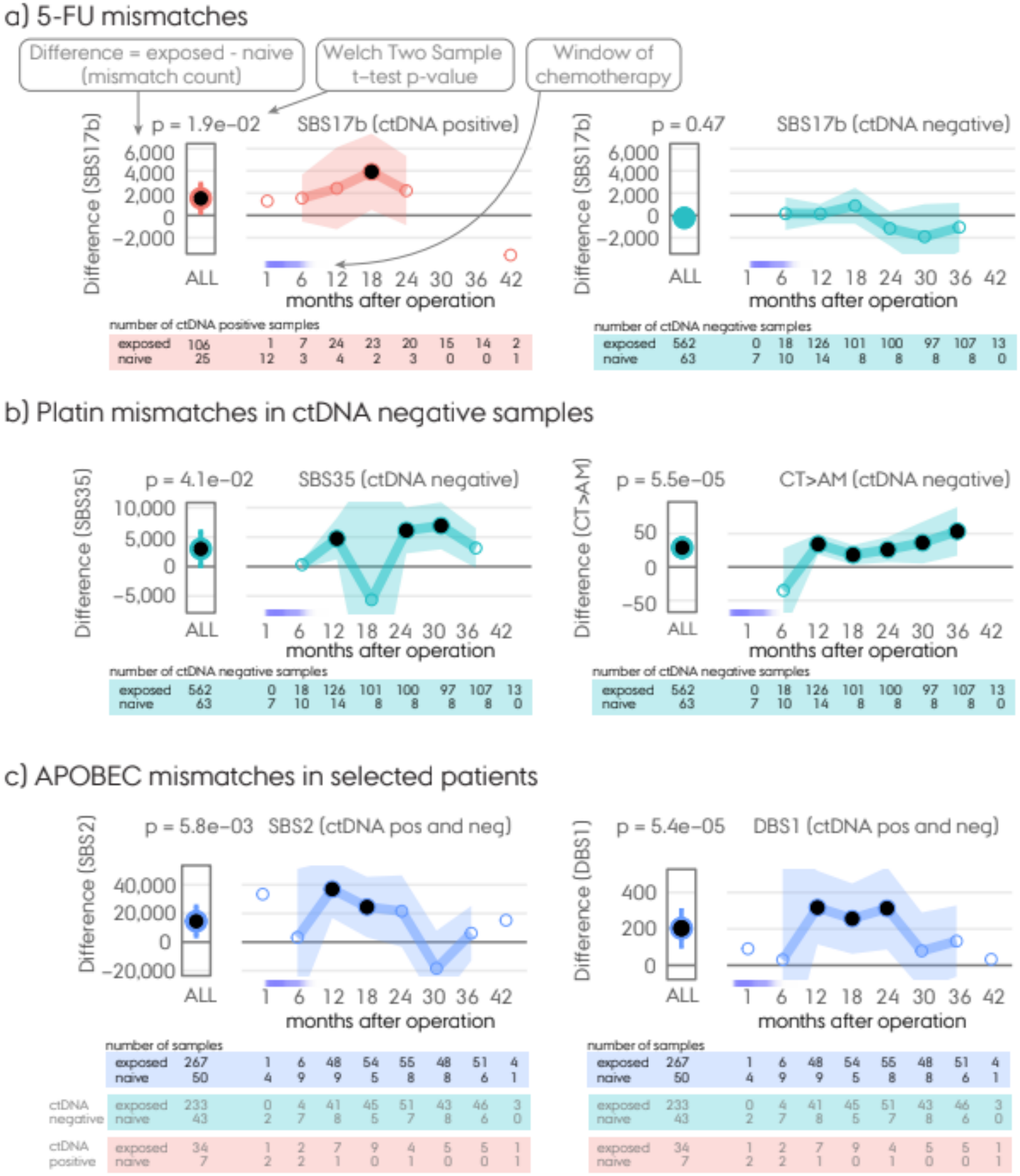
Temporal enrichment of therapy-related signatures. (**a**) Differences in the number of SBS17b mismatches between ctDNA-positive (left) or ctDNA-negative (right) therapy-exposed and naive samples across ALL and individual time points after surgery. (**b**) Differences in the number of SBS35 (left) and CT>AM (right; M = A or C) mismatches between ctDNA-negative therapy-exposed and naive samples across ALL and individual time points after surgery. (**c**) Differences in the number of SBS2 (left) and DBS1 (right) mismatches between therapy-exposed and naive samples across ALL and individual time points after surgery from a selected set of patients with high correlation between these signatures. All differences were evaluated using a Welch’s Two-Sample t-test. The mean difference and its 95% confidence interval are shown, outlining associated uncorrected p-values less than 0.05 in black. Only timepoints with 2 or more samples per group had confidence intervals and were connected with lines.

In ctDNA-negative samples, platinum-associated signature SBS35 was higher in therapy-exposed samples across time points (mean difference = 3004 mm, 95%CI: 122–5886, p = 0.041) and at individual timepoints 12, 24, and 30 months (**Fig. 5b**). SBS35 also showed higher counts with therapy exposure in ctDNA-positive samples, but this was not robust to variation in the data (**Fig. S8**), and SBS31 and DBS5 signature counts were similarly inconclusive regardless of ctDNA status.

In ctDNA-negative samples, however, direct analysis of the double-base substitution type CT>AM (M = A or C), the dominant component of DBS5, showed a clear difference between therapy-exposed and naive patients, both across aggregated time points (mean difference = 29, 95%CI: 15–43, p = 5.5e-5) and at individual time points from month 12 onward (**Fig. 5b**).

Additional associations between therapy exposure and several other signatures were observed across aggregated time points (uncorrected for multiple testing; **Fig. S8**; **Fig. S9**). These include signatures with a proposed chemotherapy link (SBS25) alongside others without one (SBSBlood, SBS5, SBS22, DBS7, DBS13) and those of unknown etiologies (DBS15, DBS17, DBS78A, DBS78B). We note that TG>CA mismatches were a shared feature of DBS17 and the de novo signatures DBS78A and DBS78B (**Additional file 5**), which may reflect a shared biological or technical mechanism, which we did not interpret further.

Based on the robust association between SBS2 and DBS1 with therapy exposure independent of ctDNA fraction (**Fig. 4a**), we hypothesized that APOBEC activity persists detectably over time. To enrich for patients with a clearer APOBEC signal, we selected the 35 patients with the strongest within-patient correlation between SBS2 and DBS1 over time (Spearman’s Rho ≥ 0.5, p<0.05; **Fig. S6**), expecting a higher signal-to-noise ratio in this subset, and aggregated samples across ctDNA status to retain statistical power. Across aggregated time points, both DBS1 (mean difference = 203 mm, 95%CI: 106–301; p = 5.4e-5) and SBS2 (mean difference = 14,509 mm, 95%CI: 4280–24,738; p = 5.8e-3) were higher in therapy-exposed samples, though the SBS2 association was less robust (**Fig. 5c**). Differences at individual time points were observed mainly between 12 and 24 months after operation.

## Discussion

While existing plasma sequencing approaches primarily target cancer detection using low-coverage WGS without matched germline sequencing ^26–28^, we aimed to characterize chemotherapy-induced mutagenesis in both tumor- and normal cell-derived cfDNA. This required deeper sequencing, repeated sampling over time, and patient-specific germline subtraction, allowing us to resolve therapy-associated mutational processes with varying statistical support, from robust associations to mismatch dynamics that warrant further etiological validation.

Our study presents evidence of genotoxic chemotherapy-induced mutational processes in the genomes of both tumor and normal cells, resolved from cfDNA mismatch analysis. Using paired-end consensus calling and strict quality filtering, we suppressed sequencing errors and germline variants, facilitating analysis of somatic mutational processes from fragment-level mismatch patterns. Some residual sequencing errors will remain in the final mismatch set. However, they are unlikely to occur in tandem and produce consensus double-base substitution (DBS) mismatches, which we overall observed at a roughly hundred-fold lower rate than SBS mismatches. Consequently, we expect higher signal-to-noise ratios for DBS mismatches. From mixed-effects modeling, we identify therapy-associated increases in mutational signatures, including SBS17b (5-fluorouracil) and DBS5 (oxaliplatin) in tumor-derived cfDNA (ctDNA), with consistent time-series resolution of SBS17b. In normal cell-derived cfDNA, mixed-effects models suggested therapy-enrichment of signatures SBS31 and SBS35 (oxaliplatin), with time-series resolution showing persistent SBS35 and CT>AM (DBS5 features). We also find that chemotherapy is associated with APOBEC-like signatures (SBS2 and DBS1) supporting elevated APOBEC activity, independent of ctDNA. These patterns suggest that treatment-related mutational processes can be resolved directly from cfDNA, enabling the concurrent detection of therapy-induced mutagenesis in both tumor and normal cell populations.

Detection of SBS17b mismatches in ctDNA is consistent with previous reports using mutation calls from ctDNA ^29^ and metastatic tumor biopsies ^34,37^ from individuals treated with 5-FU. Our inferred 5-FU tumor burden (mean difference = 1,531 mismatches) is comparable to previous reports from metastatic colorectal cancer (∼1,000 mutations) ^34,37^ and consistent with the expected excess of mismatches over called mutations. In normal cells, the modest SBS17b association in the mixed-effects model was not confirmed by time-series analysis, and differences between groups were highly variable. This is compatible with reported ranges from cultured adult colon stem cells (0–282 mutations) ^18^ and circulating lymphoid cells (0–957 mutations) ^17^. We observed the largest tumor-associated 5-FU signal one year after the end of treatment.

In ctDNA-negative samples, oxaliplatin exposure was associated with an overall increase of SBS35 mismatches (mean difference = 3,004 mm) and CT>AM double-base substitutions (mean difference = 29 mm) characteristic of the DBS5 signature. These increases are comparable with previous reports from platinum-exposed cancers (0–3,000 mutations) ^37–39^ and oxaliplatin-exposed normal adult colorectal stem cells (500–1,000 SBS35 and 5–50 DBS5 mutations) ^18^. Our SBS35-attributed mismatch burden is at the upper end of previously reported ranges, which is consistent with our expectation of excess mismatches over called mutations. Despite no further oxaliplatin exposure, CT>AM enrichment persisted up to 36 months after surgery in our data, with SBS35 showing a similar but less consistent pattern. These findings are consistent with mutations fixed in long-lived hematopoietic progenitors and inherited by their descendants, as observed years to decades after chemotherapy in a case-based study ^17^.

To further resolve the DBS5 signal, we examined its constituent substitution patterns directly, complementing the signature-based analysis. Because the platinum-associated DBS5 signature is predominantly composed of CT>AM substitutions, we focused on this substitution class. The absence of a corresponding DBS5 signal in the time-series analysis may partly reflect competition between signatures, whereby CT>AM substitutions can also contribute to the more common DBS signatures in our data (DBS13 and DBS15), potentially limiting the resolution of the rarer DBS5 signature. Our findings revealed that CT>AM substitutions were enriched in therapy-exposed, ctDNA-negative samples over time, but not in therapy-exposed, ctDNA-positive samples.

As noted in Results, we interpret the DBS1-like signal as misattributed APOBEC activity rather than UV-associated mutagenesis. Chemotherapy-associated APOBEC activity identified by mixed-effect modelling and time-series analysis in a subset of patients, suggests that treatment may trigger cytidine deamination activity in normal cells. Two non-exclusive mechanisms could plausibly link oxaliplatin exposure to APOBEC activity. First, oxaliplatin-induced DNA lesions are processed by repair pathways involving single-stranded DNA intermediates ^40^, which may serve as substrates for APOBEC-mediated deamination ^41^. Second, genotoxic stress can activate NF-κB and p63 signalling, upregulating APOBEC3A expression ^42–45^, which is capable of driving APOBEC mutagenesis ^46^. From our data, we cannot distinguish between these mechanisms, or determine whether both contribute. Notably, APOBEC3A upregulation is reported to be transient in experimental systems ^42^. This does not necessarily conflict with our observations. While enzymatic activity may be short-lived, mutations introduced during a transient burst of activity remain fixed in the genome of affected cells and are propagated to their clonal descendants. In our time-series analysis, the APOBEC-like mismatch burden increased after therapy and remained stable up to 24 months after surgery. This pattern is consistent with an early mutagenic pulse followed by clonal persistence rather than ongoing APOBEC activity. Given our limited temporal resolution, we interpret this pattern cautiously and consider it warranting confirmation in a dedicated analysis. If confirmed, this would suggest that APOBEC-associated mutations arise in long-lived hematopoietic cells early after treatment, with their subsequent detection in cfDNA reflecting ongoing turnover of descendant cells. This would parallel the mechanism proposed above for platinum-associated mutagenesis.

Chemotherapy-induced mutational processes contribute detectably to the cfDNA mismatch landscape in both tumor and normal cell populations. This matters for cfDNA-based measurements of tumor burden or clonal dynamics, since subclonal therapy-associated mismatches could add background noise to mutation-based detection methods, particularly at low ctDNA fractions. At the same time, signatures that scale specifically with ctDNA fraction, such as SBS17b, may offer a route to refining these measurements rather than merely confounding them, which would need direct testing. More broadly, our findings add to a growing understanding of how chemotherapy affects the genomes of normal tissues alongside its intended effects on the tumor.

## Materials and Methods

### Study design

#### Participants and availability of samples, whole genome sequencing, and ctDNA data

Here, we reanalyzed data from a previous whole-genome sequencing-based ctDNA detection study that included 45 healthy controls and 144 stage III colorectal cancer patients ^29^. The patients received standard-of-care curative-intent treatment between 2012 and 2019. They were originally selected from the colorectal cancer research biobank at Aarhus University Hospital, based on the diagnosis of stage III and the availability of serial plasma samples collected preoperatively, postoperatively, and every three months for up to three years after surgery. Basic clinical characteristics and sample availability are presented in **Fig. 1a-1b**.

For each participant, Illumina NovaSeq paired-end whole-genome sequencing data (read length: 2 x 150 bp) were available from normal DNA (buffy coat) and plasma cfDNA samples ^29^. The median coverage was 25 (min 20, max 100) for normal DNA and 28 (min 18, max 152) for cfDNA.

All cfDNA samples from cancer patients had previously estimated fractions of circulating tumor DNA (ctDNA; **Fig. 1c**). Details on sample collection, processing to plasma and buffy coat, DNA extraction, whole-genome sequencing, as well as ctDNA detection and quantification are provided in Frydendahl *et al*. ^29^. Classification of samples as ctDNA-positive or ctDNA-negative was based on the ctDNA detection assay and did not account for clinical relapse status.

### Consensus calling

We leveraged the short fragment length of cfDNA (mean ± sd: 167 ± 28bp; **Fig. S10**) to identify overlaps of properly paired paired-end reads (bitwise flag 0x2 ^47^). Only high-quality bases (base quality = 37) supported by both the forward and reverse reads of a read pair were called consensus bases, inspired by Lin *et al.* 2024 ^48^. From the consensus base calls, reference mismatches were classified as either single-base (SBS) or double-base substitutions (DBS) and summarized according to their canonical strand-agnostic substitution type as per the COSMIC mutational signature database (**Fig. 1d-e**) ^49^. Double-base substitution mismatches were required to meet the quality criteria on both the neighboring mismatched consensus bases on the same read (**Fig. 2f**). Our consensus calling algorithm is implemented as a Rust package, Pairbase, to allow fast and memory-efficient processing of billions of whole-genome reads in minutes (https://github.com/JakobSkouPedersenLab/pairbase).

### The mismatch rate

The mismatch rate was defined as the ratio of SBS or DBS consensus mismatches (*N_mm*) to the total number of opportunities, where opportunities represent consensus read bases (*N_readbases*) meeting the same quality criteria as consensus mismatches. For each sample, *i,* we calculated both the overall mismatch rate,

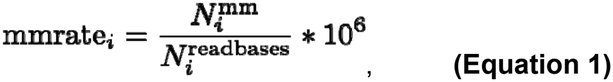

and the rate of individual mismatch subtypes,

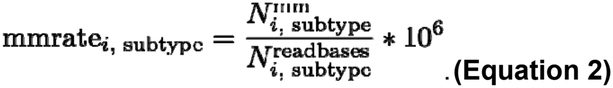

#### The SBS17b motif rate

We identified 4,000 k-mers (k = 11) with the highest similarity to the AAAACTT motif, a motif we previously determined to be characteristic of signature SBS17b ^36^. The motif was encoded as a position-weight matrix, and the similarity of each 11-mer was computed as the sum of its positional weights across the sequence. The mismatch rates were computed similarly to SBS mismatch rates, using k-mer opportunities in place of trinucleotide opportunities.

### Read and base filtering

To enrich the mismatch data for somatic mutations, we sought to exclude patient-specific germline variants and sequencing errors through high-powered germline calling (**Fig. 2a**) and strict read-level quality criteria (**Fig. 2b**).

#### Selection of high-confidence reads

We applied several stringent quality filters to retain only high-confidence reads

- not optical or PCR duplicates (SAM flag 0x400)
- not secondary alignment (SAM flag 0x100)
- with mapping quality equal to 60 (max Illumina mapping quality)
- with at most two mismatches per read
- not soft-clipped
- not containing insertions or deletions
- with a properly paired mate (SAM flag 0x2)

#### Germline filtering

To exclude germline variants, we called and eliminated SNPs and INDELs from aggregated buffy coat and plasma samples from each patient, obtaining aggregated mean read depths of 500X (**Fig. S4**). We used the bcftools (v1.9) SNP calling pipeline ^50^ to call SNPs in well-powered regions with a minimal read depth of 100X after sample aggregation. Variant calls with a quality score >20 were classified as germline using a one-sided binomial test against the expected heterozygous allele distribution, excluding variants with significantly fewer alternative reads than expected (p < 10^-10^). This allowed us to sensitively identify and remove all mismatches overlapping each patient’s SNPs.

The following functions and parameters were used:

1. bcftools mpileup -b <list of input files> -B --max-depth 300 --min-MQ 60 --min-BQ 37 -r <chromosome> -Ou --annotate FORMAT/AD,DP -f <hg38 reference>
2. bcftools call --ploidy GRCh38 --keep-alts --variants-only --multiallelic-caller -o <output> -Oz --threads <ncores> <input>
3. bcftools filter -i ‘QUAL>=20’ -Ou <input>
4. bcftools query -f ’%CHROM\t%POS0\t%END\t%REF,%ALT[\t%AD]\n’ <input>
5. custom binomial test and filters

#### Removal of known problematic regions

To minimize false-positive calls, we excluded genomic regions known for their high error rates, such as centromeric and telomeric regions defined by repeat structure and low mapping quality. These problematic regions (blacklists) were retrieved from the UCSC Genome Browser ^51,52^:

- ENCODE blacklist (v2; 227 Mb)
- GRC Exclusions (1.5 Mb)
- UCSC UnusualRegions (220 Mb)
- Centromeres (60 Mb)
- Telomeres (480 kb)

This resulted in a total non-overlapping genomic span of 448 Mb (**Fig. 2b**).

#### Removal of abnormal-depth regions

To ensure robust mismatch detection, we excluded positions covered by fewer than 100 reads, as low coverage limits the power to call germline SNPs, and thus, mismatches in such regions might originate from germline SNPs. Conversely, regions with extremely high read depths may represent repeat regions sponging reads with matching repeat sequences. Thus, regions with read depth higher than three times the mean were removed from the analysis.

#### Removal of panel of normals recurrent mismatch positions

Plasma samples from 45 healthy control individuals represented a panel of normals used to identify sets of genomic positions with recurrent mismatches and elevated error levels. Control plasma samples were processed identically to patient plasma samples, including whole genome sequencing, high-confidence read selection, and mismatch consensus calling. Positions mismatched across two or more healthy controls were included in the panel of normals used to exclude mismatches found in patient samples.

### Statistical methods

#### Mutational signature analysis

Mutational signature analysis was performed on the consensus mismatch counts from all plasma samples using SigProfilerExtractor (v1.2.0) ^53^ and SigProfilerAssignment (v0.2.1) ^54^ following the proposed workflow of Maura *et al.* 2019 ^55^.

This initial signature discovery identified 50 samples with contributions from signatures SBS45 (possibly oxidative DNA damage introduced during sample handling or sequencing), SBS54 (possible germline contamination), and SBS59 (possible sequencing artifact; **Fig. S11**) from the COSMIC signature database v3.4 ^49^. These samples were excluded from analysis.

A second run of signature discovery was performed on the remaining samples. The suggested SBS and DBS signature solutions (**Additional file 2-3**) were compiled together with biologically relevant reference signatures SBSBlood ^9,11,17^, SBS17b, SBS31, and SBS35, and used as a reference set for signature fitting with SigProfilerAssignment (v0.2.1) generating the final signature solution used for analysis (**Additional file 4-5**).

#### Regression analysis with linear mixed models

We modelled mutational signature activities using linear mixed-effects models. For each signature {*s*}, we modelled its activity *A*_{*s,i*} across all samples {*i*} simultaneously as a function of ctDNA fraction (\beta^1), therapy exposure status (\beta^2), their interaction (\beta^3), age (\beta^4), and sex (\beta^5). To account for repeated measurements from the same patients, we included a random intercept at the patient level, *b_*patient(*i*). All models were fitted using the ’lme’ function from ’nlme’ in R.

For a given signature, the model was:

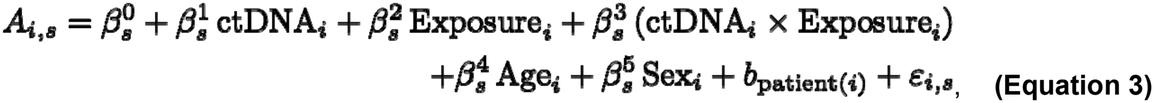

Where **b_patient(i)_ ∼ N(0,σ^2^)** is a patient-level random intercept shared by all samples from the same patient, and **σ_i,s_ ∼ N(0,σ^2^)** is the residual error. P-values from all models were adjusted for multiple testing using the Benjamini–Hochberg procedure to obtain q-values. Coefficients with q-values below 0.1 were highlighted.

#### Signature correlation and selection of patients for sub-analysis

Pairwise comparisons between SBS and DBS signature activities across all samples were evaluated using a Spearman correlation test (**Fig. S6a**). Similarly, within-patient correlations between SBS2 and DBS1 were evaluated (**Fig. S6b**). A p-value threshold of 0.05 was used to select patients with a positive correlation between SBS2 and DBS1 for sub-analyses.

#### Time-series analysis

To rule out that ctDNA-negative findings were driven by trace amounts of tumour-derived DNA below the limit of detection, we applied conservative filtering in the time-series analysis, which relied on dichotomized ctDNA status rather than continuous ctDNA fractions. Specifically, we excluded ctDNA-negative samples from patients who subsequently relapsed, as well as post-operative samples collected before completion of chemotherapy in non-relapsed patients, as both scenarios may include samples with undetectable but non-zero ctDNA.

Postoperative time points were grouped into bins across the study period, corresponding to the first month after surgery (months 0–1) and every 6 months thereafter. Differences in mismatch statistics between therapy-exposed and naive samples at aggregated and individual time points were evaluated using a two-sample Welch’s t-test. P-values below 0.05 were highlighted in bold.

### Software

Mismatch detection was performed using Pairbase, a Rust-based command-line tool designed for fast detection of consensus mismatches and opportunities in whole-genome sequenced cell-free DNA. SNP calling was performed using bcftools (v1.9). Benchmarking of intermediate filtering steps was performed using samtools (v1.18) and pysam (v0.19.1). Statistical data analysis and visualization were carried out using R (v3.6.2) with data.table (v1.14.8), tidyverse (v1.3.1), stats (v3.6.2), and nlme (v3.1-155).

### Ethics declarations

All methods were carried out in accordance with relevant guidelines and regulations. The present study is a secondary analysis of sequencing and clinical data generated by Frydendahl *et al*. ^29^ and was approved by the Danish National Committee on Health Research Ethics (National Videnskabsetisk Komité, case no. 2209211). The original study was approved by the Committees on Biomedical Research Ethics in the Central Region of Denmark (case nos. 1-16-02-453-14 and 1-10-72-3-18) and was performed in accordance with the Declaration of Helsinki. All participants provided written informed consent.

## Supporting information

Additional File 2: SBS96_denovo_selection_and_COSMIC_decomposition

Additional file 3: DBS78_denovo_selection_and_COSMIC_decomposition

Additional File 4: SBS_96_plots_fitted

Additional File 5: DBS_78_plots_fitted

## Data availability

All sequencing and clinical data analyzed in this study were generated by Frydendahl *et al*. ^29^ and are available under controlled access from the GenomeDK Data Library (accession GDK000005, https://genome.au.dk/library/GDK000005/), where the procedure for requesting access is described. Source data for selected figures are provided as Supplementary Data.

## Code availability

The paired-end consensus calling algorithm and options for quality filtering are available as a Rust package, Pairbase, on GitHub (https://github.com/JakobSkouPedersenLab/pairbase).

## Acknowledgment

All computing was performed at the GenomeDK high-performance computing facility. We thank GenomeDK and Aarhus University for providing computational resources and support that contributed to these research findings.

## Contributions

JSP, CLA, and GAP conceived the project. GAP performed data processing and analysis, with contributions to mismatch analysis from AKS, SB, MD, and RS. LRO implemented paired-end consensus calling in Rust. JSP supervised the development of statistical methods, data analysis, and manuscript preparation, with contributions from CLA and GAP. CLA supervised clinical annotation use and interpretation, with input from BEL, DCF, ABF, and MHR. GAP prepared figures and drafted the manuscript. All authors read and approved the final manuscript.

## Corresponding author

Correspondence to Jakob Skou Pedersen.

## Supplementary information

Additional file 1: Supplementary Figures 1–11

Additional file 2: Discovery of SBS signatures

Additional file 3: Discovery of DBS signatures

Additional file 4: Fitting to SBS signatures

Additional file 5: Fitting to DBS signatures

## Source data

Source Data provided to support Fig. 2, 3, 4, 5.

