## Additional File 1: Figures S1-11 for "Longitudinal cell-free DNA sequencing reveals persistent platinum mutational signatures in normal cells after chemotherapy and evidence of APOBEC mutagenesis"

### Supplementary Figure 1. Samples per patient

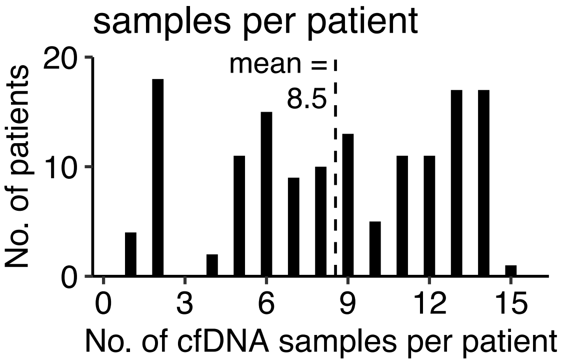

### Supplementary Figure 2. Distribution of ctDNA fraction

a) Linear x-axis scale

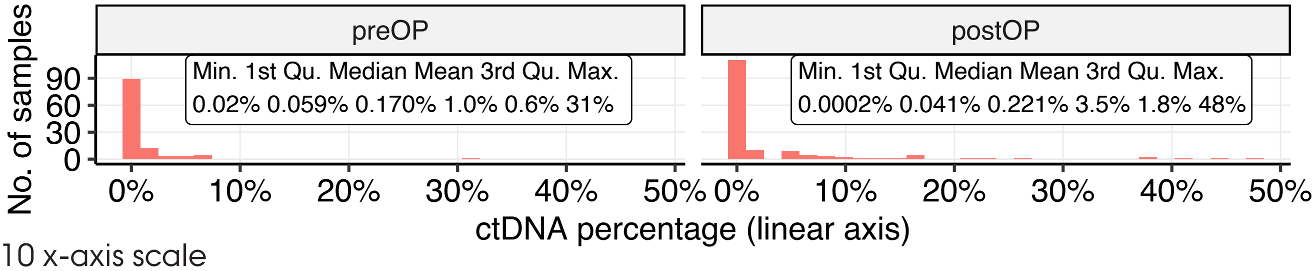



b) Log10 x-axis scale

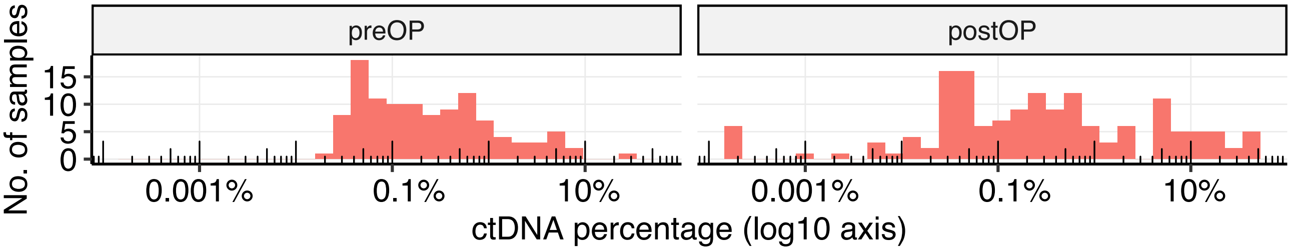

### Figure S3. Benchmarks of error correction

a) Summary statistics of each filtering step

b) Single-base substitution mismatch profile

c) Double-base substitution mismatch profile

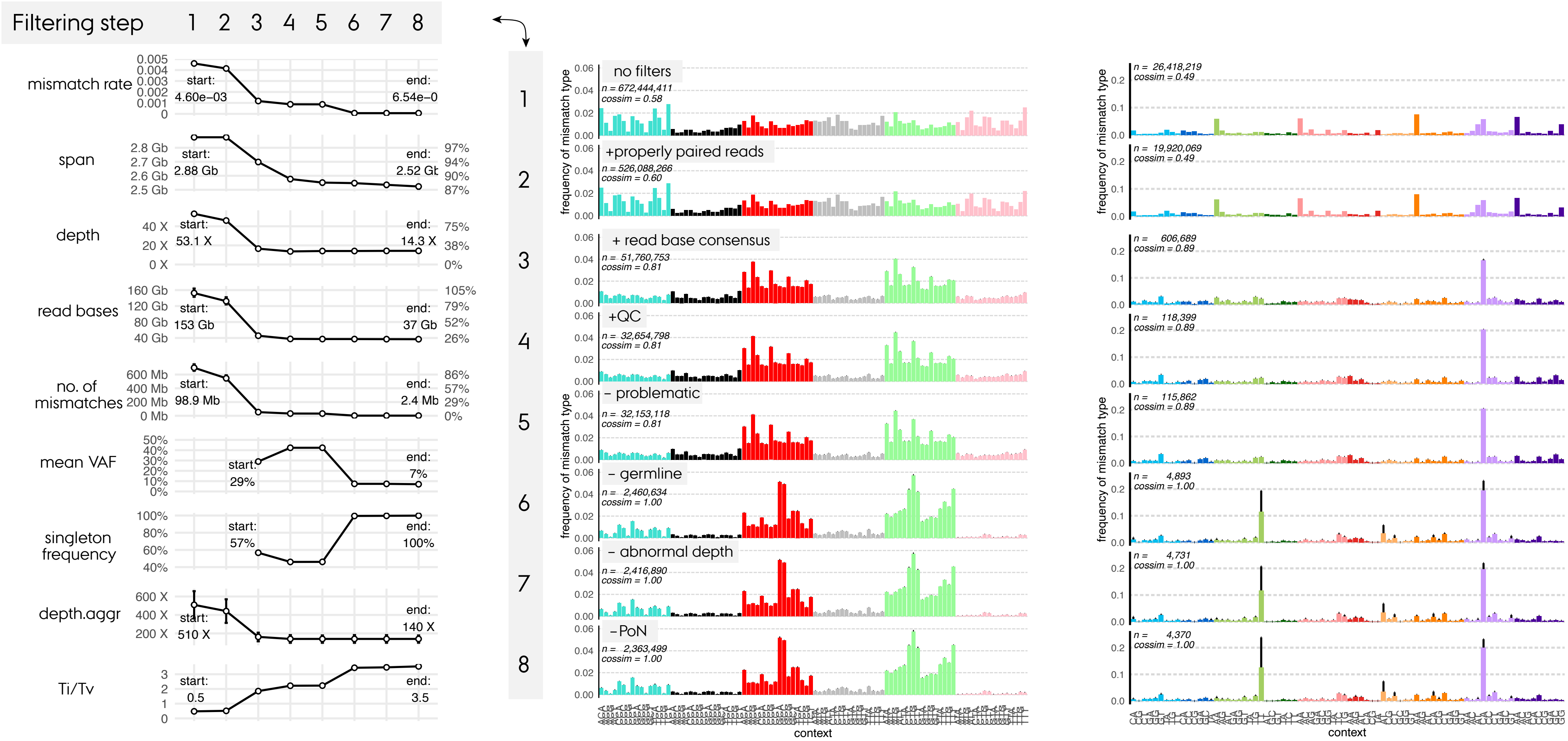

### Figure S4. Benchmark statistics

| Filtering step | | SBS mismatch rate | DBS mismatch rate | no. of mismatches | read bases | span | mean depth | Aggregated mean depth | singleton frequency | mean position vaf | expected min vaf |
|---|---|---|---|---|---|---|---|---|---|---|---|
| 1 | no filters | 4,602 /Mb | NA /Mb | 699 Mb | 153 Gb | 2.88 Gb | 53.1 X | 510 X | NA% | NA% | NA% |
| 2 | +properly paired reads | 4,143 /Mb | NA /Mb | 546 Mb | 132 Gb | 2.88 Gb | 46 X | 442 X | NA% | NA% | NA% |
| 3 | + read base consensus | 1,175 /Mb | 13.6 /Mb | 53.6 Mb | 45.7 Gb | 2.7 Gb | 16.6 X | 163 X | 56.7% | 29.5% | 6.4% |
| 4 | +QC | 873 /Mb | 3.41 /Mb | 32.9 Mb | 37.7 Gb | 2.58 Gb | 13.7 X | 140 X | 46% | 42.4% | 7.7% |
| 5 | – problematic | 868 /Mb | 3.37 /Mb | 32.4 Mb | 37.3 Gb | 2.55 Gb | 14.1 X | 140 X | 46.1% | 42.4% | 7.5% |
| 6 | – germline | 67.1 /Mb | 0.161 /Mb | 2.48 Mb | 37.3 Gb | 2.55 Gb | 14.1 X | 140 X | 99.5% | 7.4% | 7.5% |
| 7 | – abnormal depth | 66.3 /Mb | 0.158 /Mb | 2.44 Mb | 37.1 Gb | 2.54 Gb | 14.3 X | 140 X | 99.7% | 7.4% | 7.4% |
| 8 | –PoN | 65.4 /Mb | 0.148 /Mb | 2.4 Mb | 37 Gb | 2.52 Gb | 14.3 X | 140 X | 99.9% | 7% | 7.4% |


SBS mismatch rate
DBS mismatch rate
no. of mismatches
read bases
span
mean depth
Aggregated mean depth
singleton frequency
mean position vaf
expected min vaf


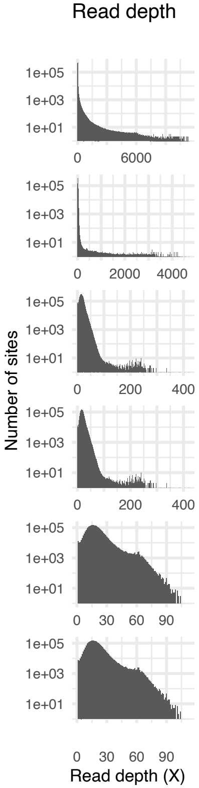



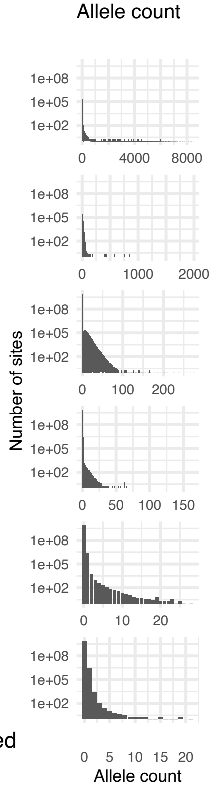



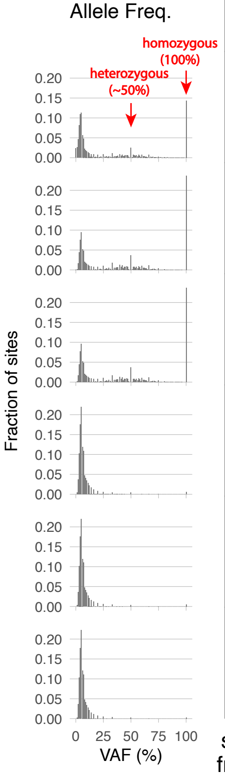

### Figure S5. Mixed-effects modelling of mutational signatures.

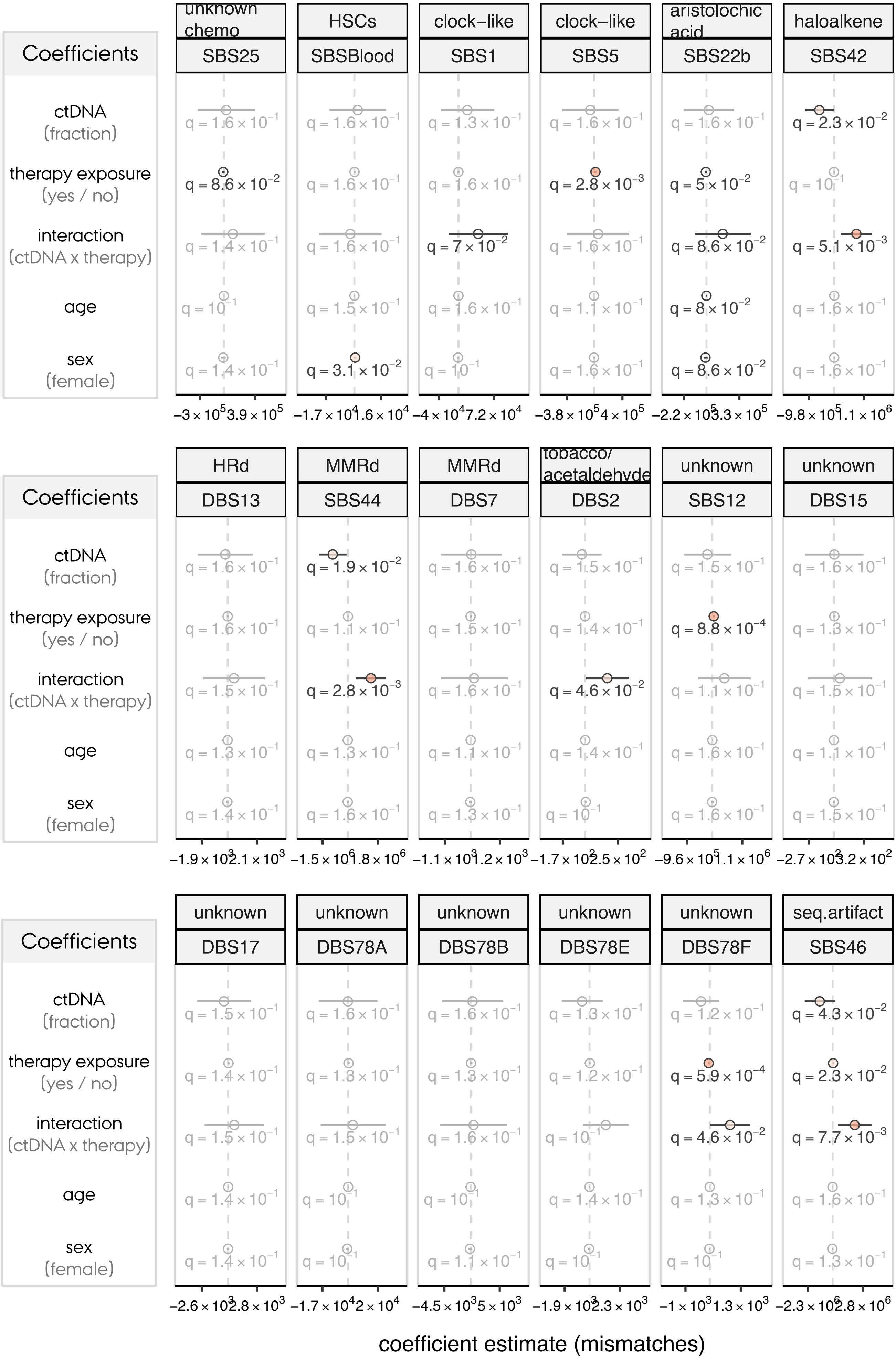


Estimate ($\beta$) ± 1.96 standard error Benjamini–Hochberg adjusted p–values (q)

### Figure S6. Signature correlation structure

#### a) Signature correlation structure

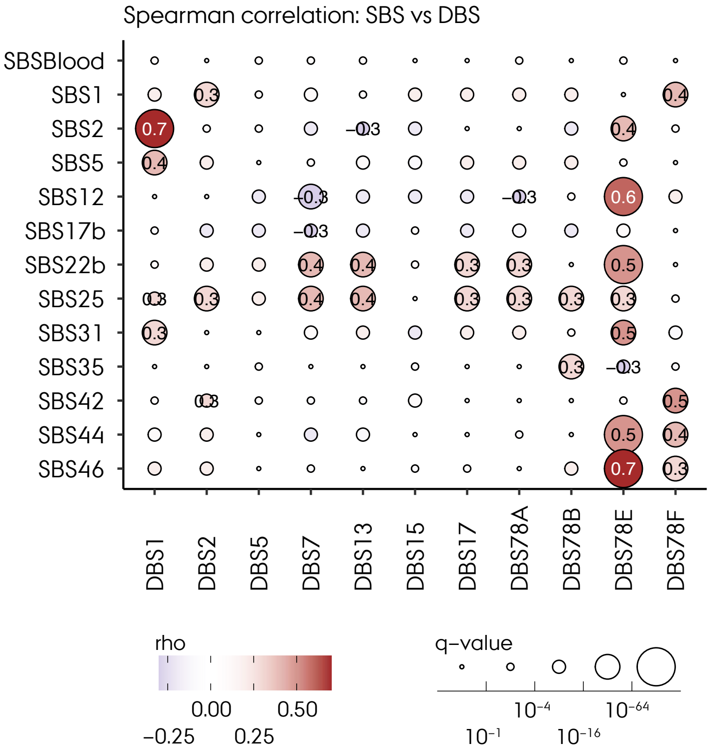



#### b) Patient-level correlation between SBS2 and DBS1

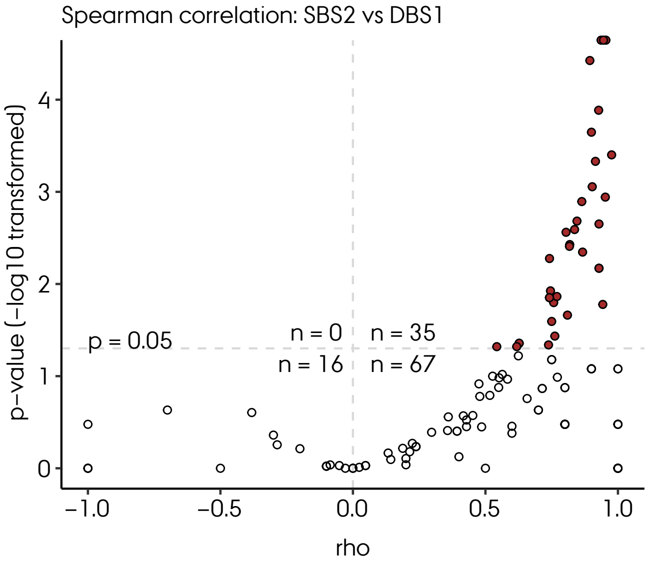

### Figure S7. SBS17b motif

a) Mixed-effects model coefficients

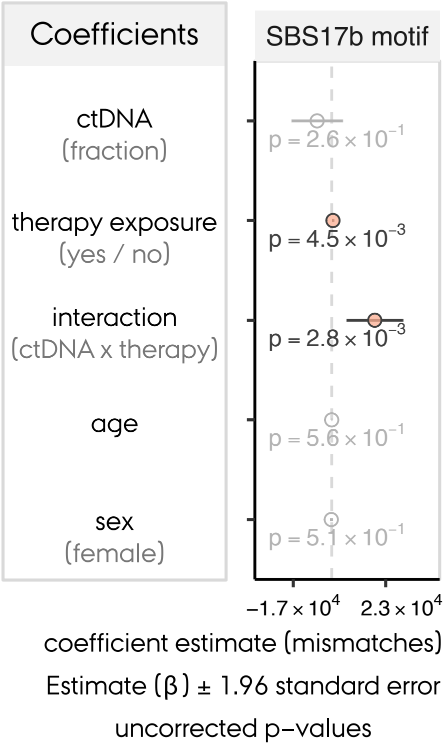



b) Simple linear regression

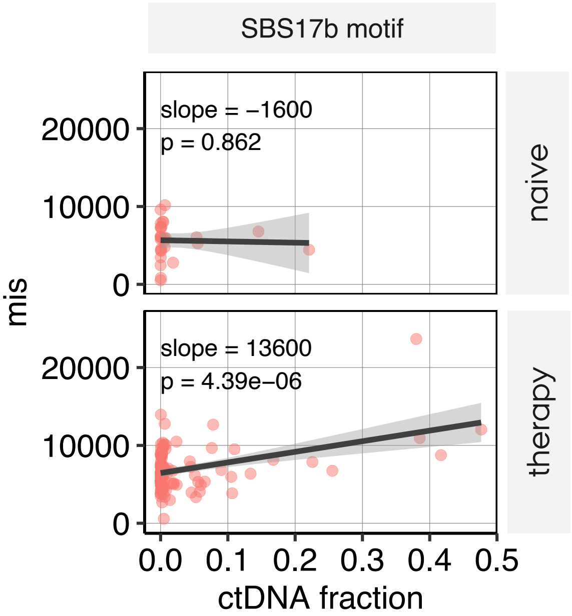

### Figure S8. Time-series analysis of chemotherapy signatures

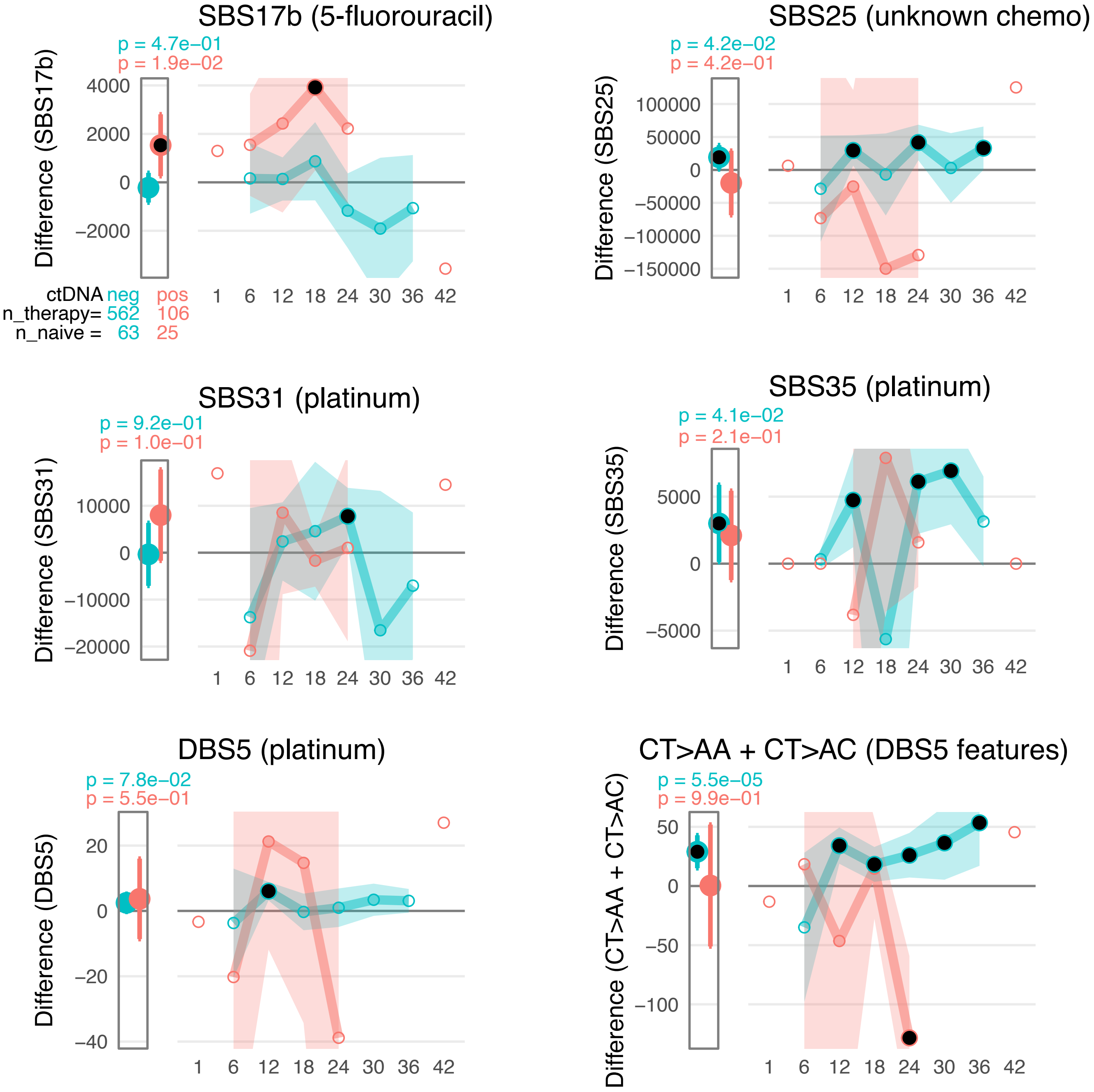

### Supplementary Figure 9. Time-series correlation with signatures

#### Single-base substitution signatures

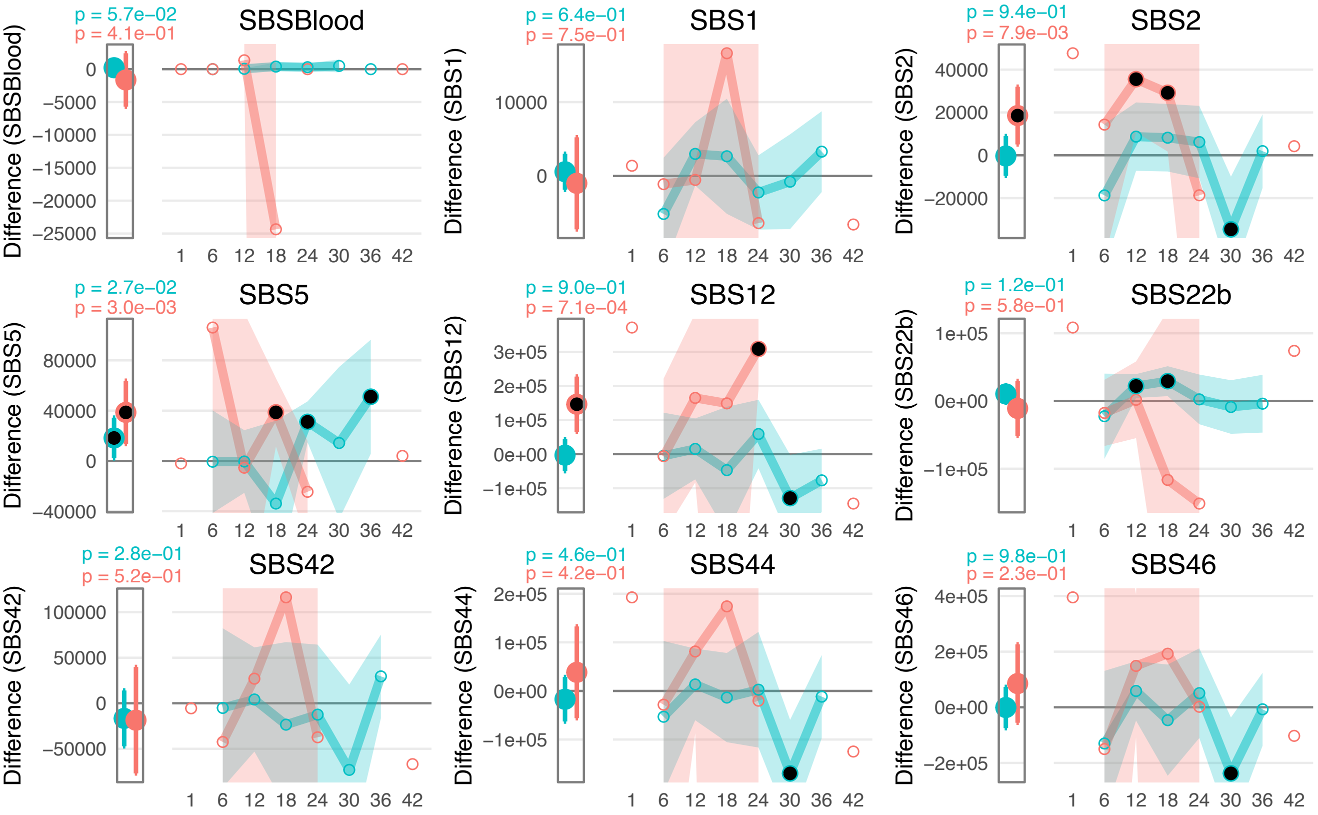


#### Double-base substitution signatures

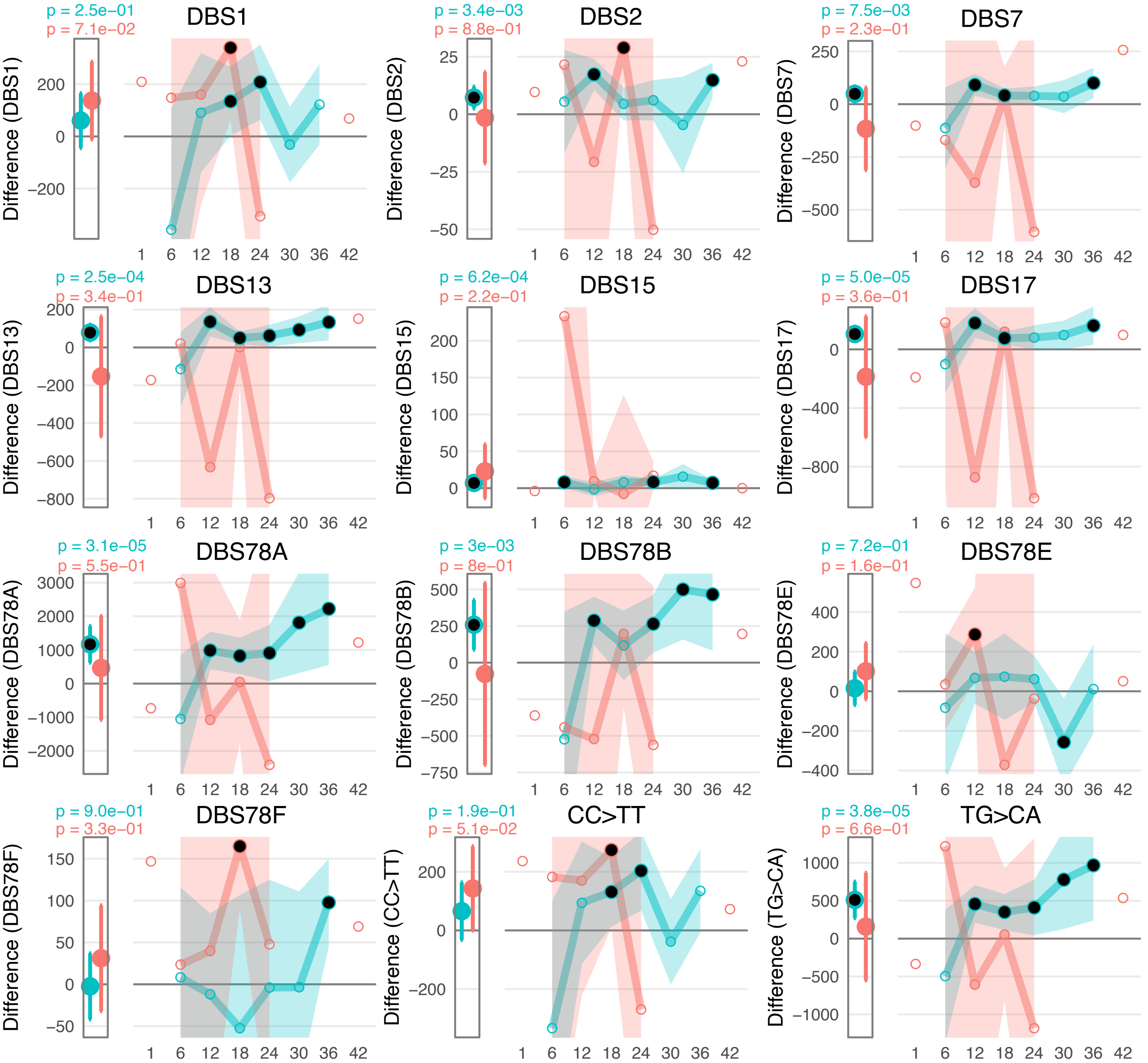

### Figure S10. Properties of cfDNA fragment length

a) Fragment length distribution of cfDNA

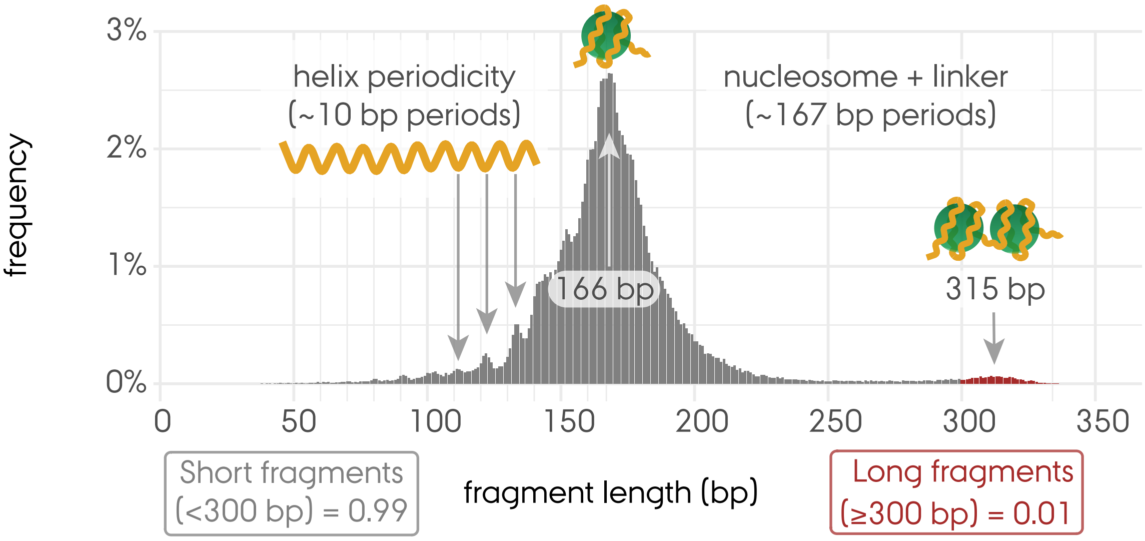


b) Consensus length as a function of fragment length

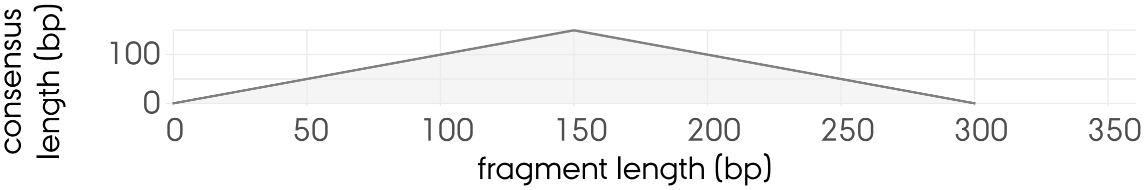


c) Consensus coverage as a function of fragment length

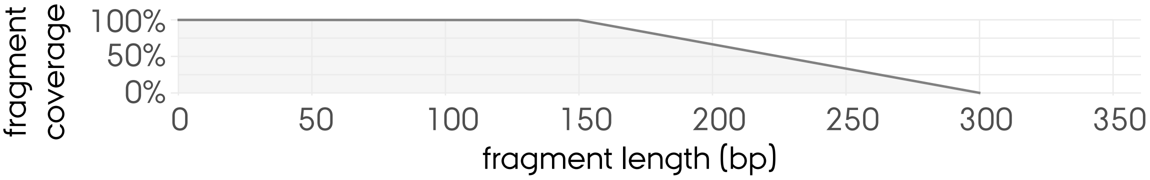

### Supplementary Figure 11. Batch dependency of artifact signatures

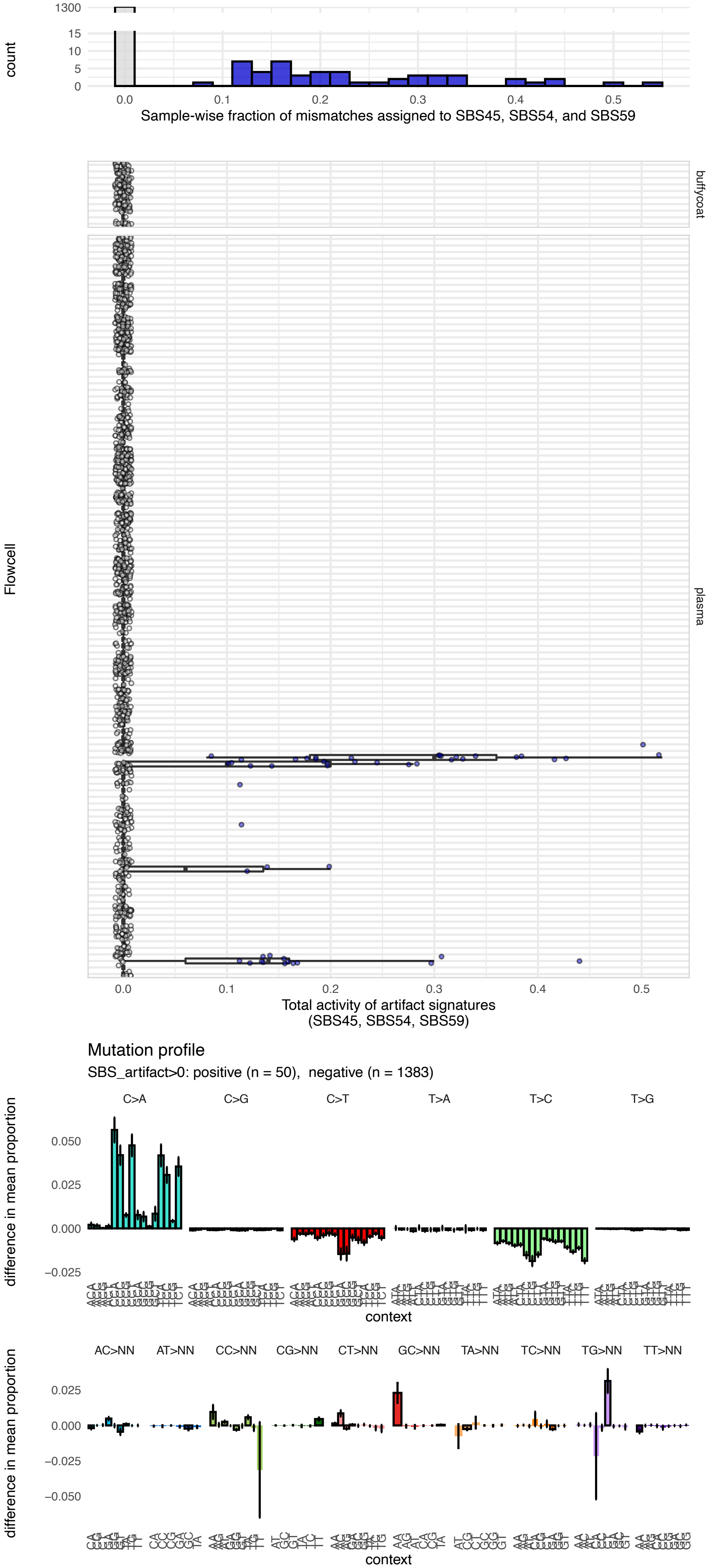
