## Additional file 3: DBS78_denovo_selection_and_COSMIC_decomposition for "Longitudinal cell-free DNA sequencing reveals persistent platinum mutational signatures in normal cells after chemotherapy and evidence of APOBEC mutagenesis"

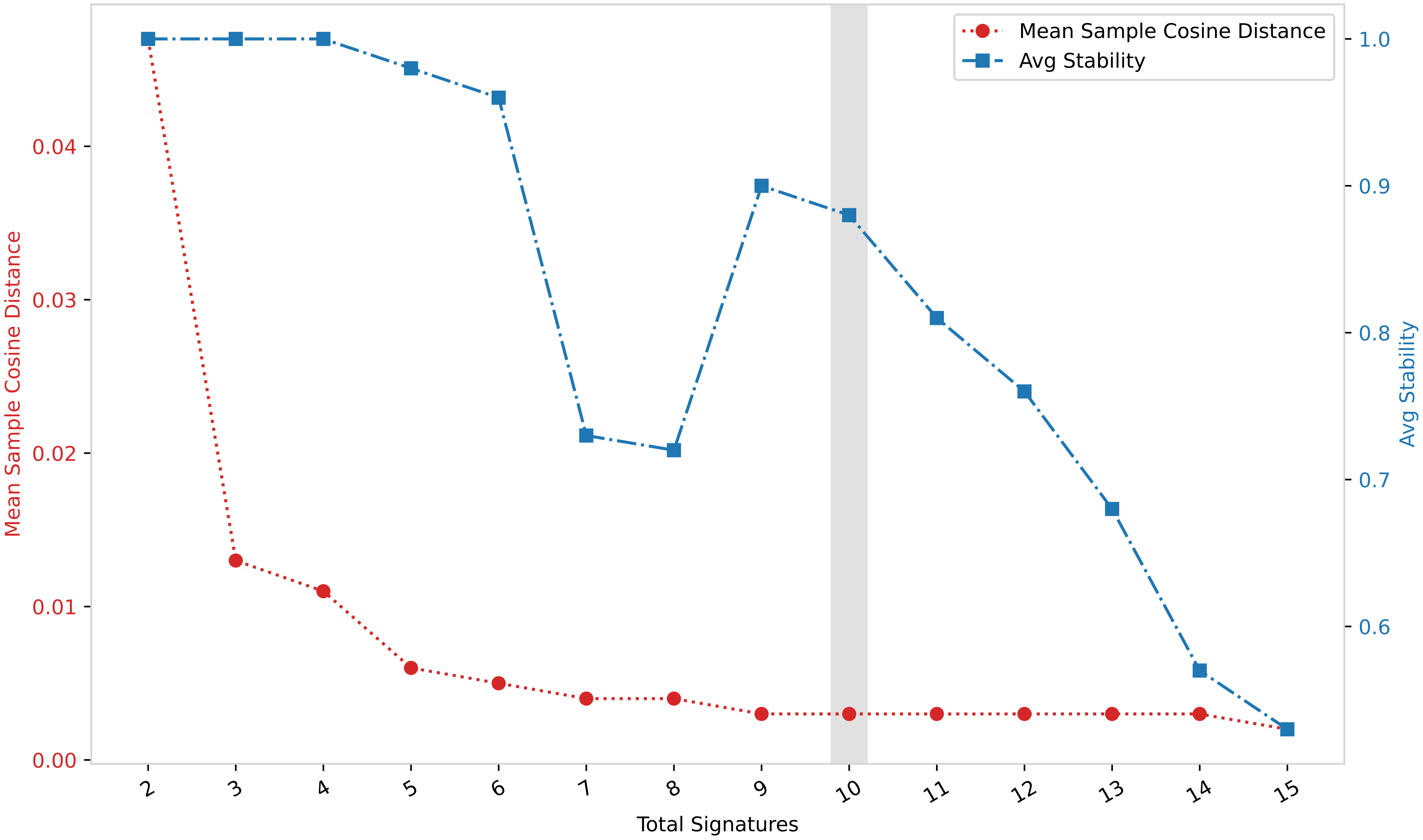

Mean Sample Cosine Distance
Avg Stability
Mean Sample Cosine Distance
0.04
0.03
0.02
0.01
0.00
Avg Stability
1.0
0.9
0.8
0.7
0.6
Total Signatures

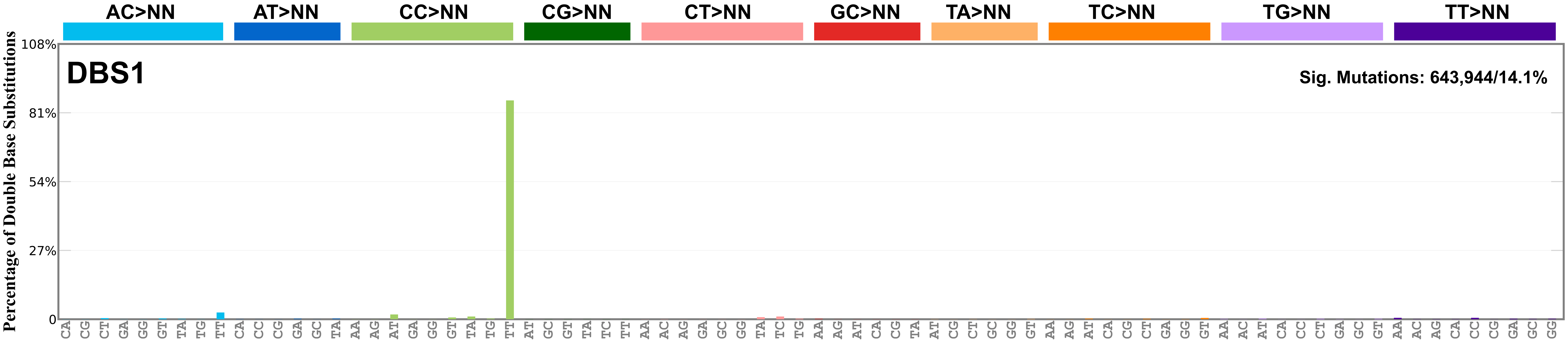

AC>NN
AT>NN
CC>NN
CG>NN
CT>NN
GC>NN
TA>NN
TC>NN
TG>NN
TT>NN
DBS1
Sig. Mutations: 643,944/14.1%
Percentage of Double Base Substitutions
108%
81%
54%
27%
0
CA CG CT GA GG GT TA TG TT
CA CC CG GA GC TA
AA AG AT GA GG GT TA TG TT
AT GC GT TA TC TT
AA AC AG GA GC GG TA TC TG
AA AG AT CA CG TA
AT CG CT GC GG GT
AA AG AT CA CG CT GA GG GT
AA AC AT CA CC CT GA GC GT
AA AC AG CA CC CG GA GC GG

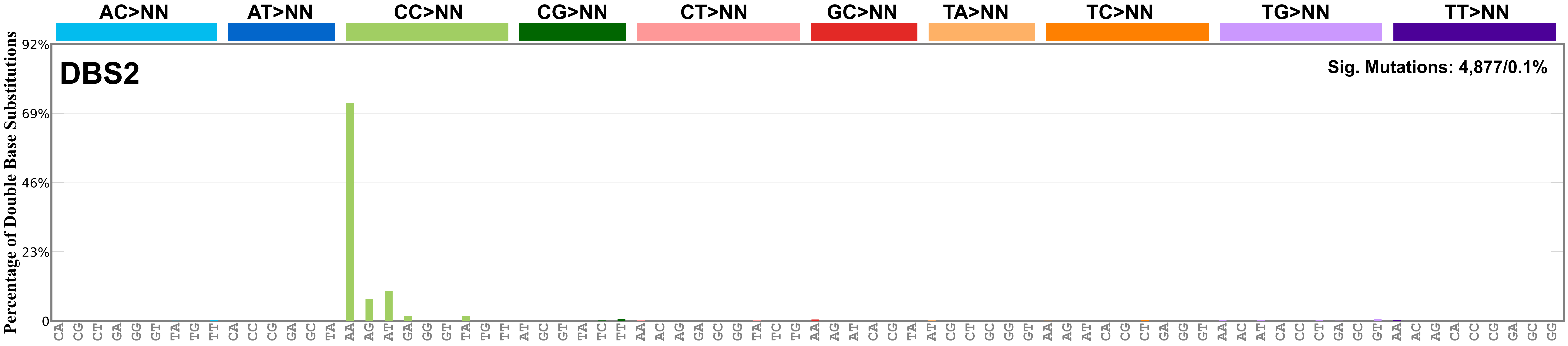

AC>NN
AT>NN
CC>NN
CG>NN
CT>NN
GC>NN
TA>NN
TC>NN
TG>NN
TT>NN
DBS2
Sig. Mutations: 4,877/0.1%
Percentage of Double Base Substitutions
92%
69%
46%
23%
0
CA CG CT GA GG GT TA TG TT
CA CC CG GA GC TA
AA AG AT GA GG GT TA TG TT
AT GC GT TA TC TT
AA AC AG GA GC GG TA TC TG
AA AG AT CA CG TA
AT CG CT GC GG GT
AA AG AT CA CG CT GA GG GT
AA AC AT CA CC CT GA GC GT
AA AC AG CA CC CG GA GC GG

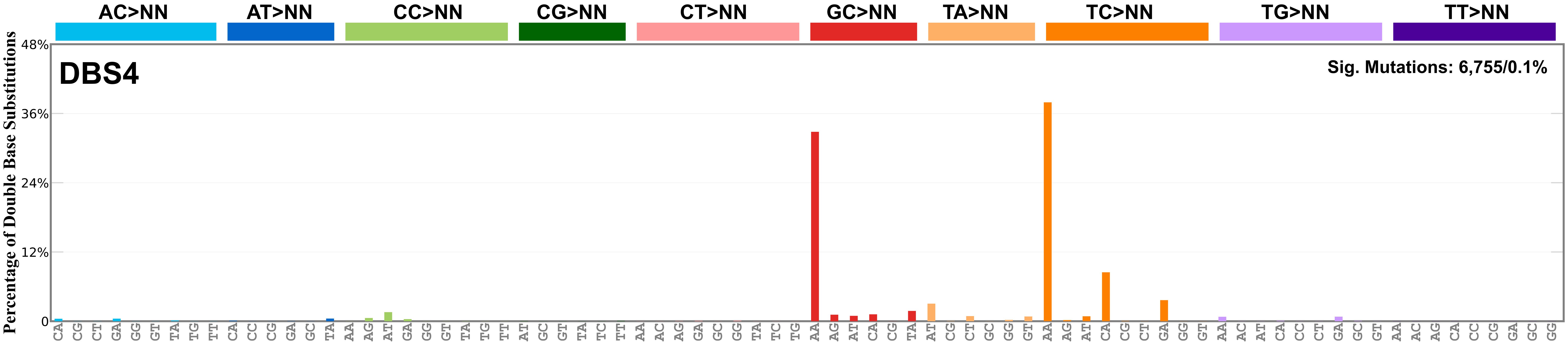

AC>NN
AT>NN
CC>NN
CG>NN
CT>NN
GC>NN
TA>NN
TC>NN
TG>NN
TT>NN
Percentage of Double Base Substitutions
48%
36%
24%
12%
0
DBS4
Sig. Mutations: 6,755/0.1%
CA CG CT GA GG GT TA TG TT
CA CC CG GA GC TA
AA AG AT GA GG GT TA TG TT
AT GC GT TA TC TT
AA AC AG GA GC GG TA TC TG
AA AG AT CA CG TA
AT CG CT GC GG GT
AA AG AT CA CG CT GA GG GT
AA AC AT CA CC CT GA GC GT
AA AC AG CA CC CG GA GC GG

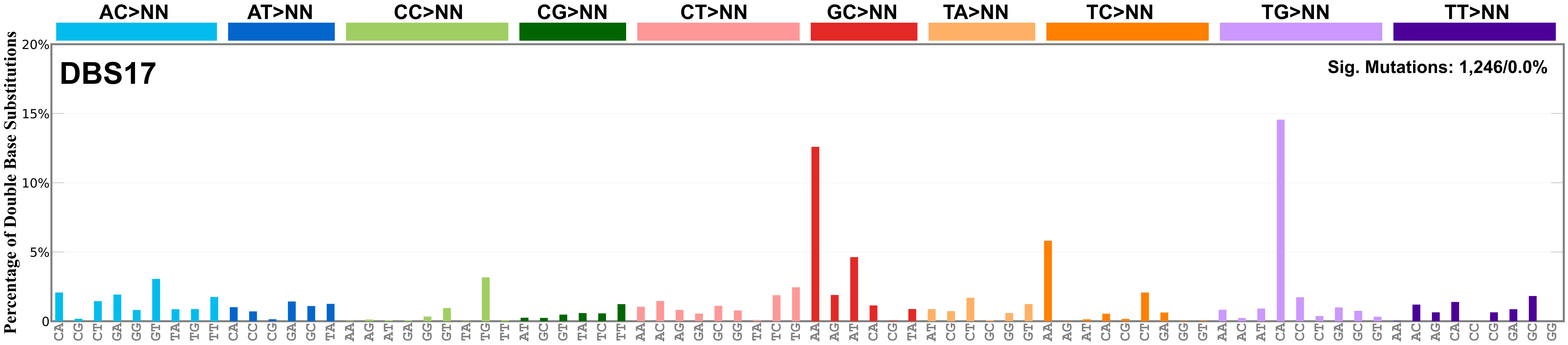

AC>NN
AT>NN
CC>NN
CG>NN
CT>NN
GC>NN
TA>NN
TC>NN
TG>NN
TT>NN
DBS17
Sig. Mutations: 1,246/0.0%
Percentage of Double Base Substitutions
20%
15%
10%
5%
0
CA CG CT GA GG GT TA TG TT
CA CC CG GA GC TA
AA AG AT GA GG GT TA TG TT
AT GC GT TA TC TT
AA AC AG GA GC GG TA TC TG
AA AG AT CA CG TA
AT CG CT GC GG GT
AA AG AT CA CG CT GA GG GT
AA AC AT CA CC CT GA GC GT
AA AC AG CA CC CG GA GC GG

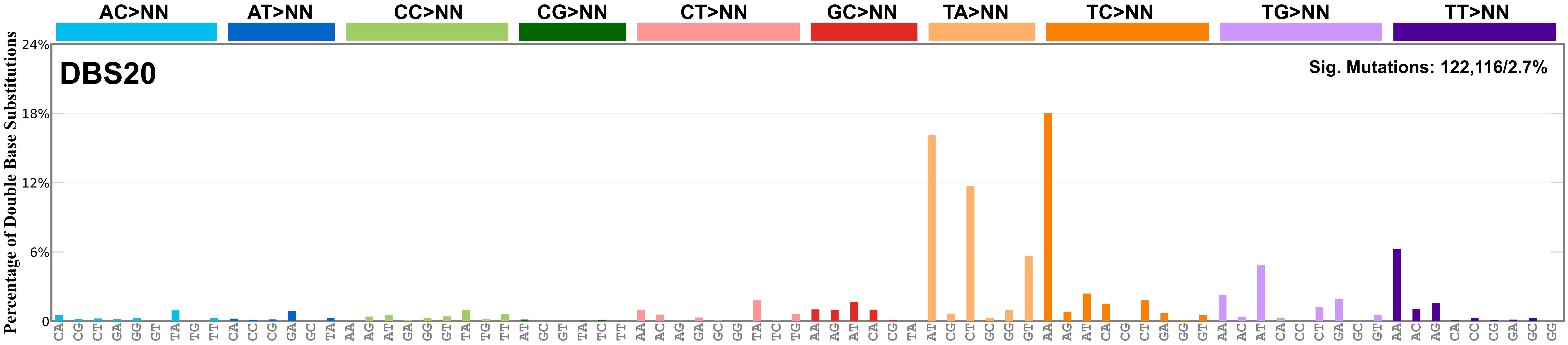

AC>NN
AT>NN
CC>NN
CG>NN
CT>NN
GC>NN
TA>NN
TC>NN
TG>NN
TT>NN
DBS20
Sig. Mutations: 122,116/2.7%
Percentage of Double Base Substitutions
24%
18%
12%
6%
0
CA CG CT GA GG GT TA TG TT
CA CC CG GA GC TA
AA AG AT GA GG GT TA TG TT
AT GC GT TA TC TT
AA AC AG GA GC GG TA TC TG
AA AG AT CA CG TA
AT CG CT GC GG GT
AA AG AT CA CG CT GA GG GT
AA AC AT CA CC CT GA GC GT
AA AC AG CA CC CG GA GC GG

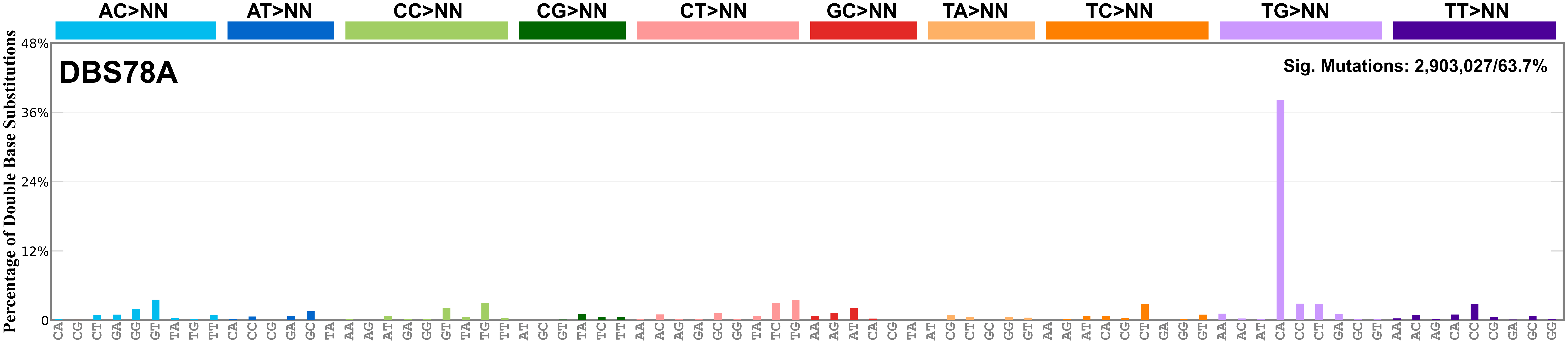

AC>NN
AT>NN
CC>NN
CG>NN
CT>NN
GC>NN
TA>NN
TC>NN
TG>NN
TT>NN
DBS78A
Sig. Mutations: 2,903,027/63.7%
Percentage of Double Base Substitutions
48%
36%
24%
12%
0
CA CG CT GA GG GT TA TG TT
CA CC CG GA GC TA
AA AG AT GA GG GT TA TG TT
AT GC GT TA TC TT
AA AC AG GA GC GG TA TC TG
AA AG AT CA CG TA
AT CG CT GC GG GT
AA AG AT CA CG CT GA GG GT
AA AC AT CA CC CT GA GC GT
AA AC AG CA CC CG GA GC GG

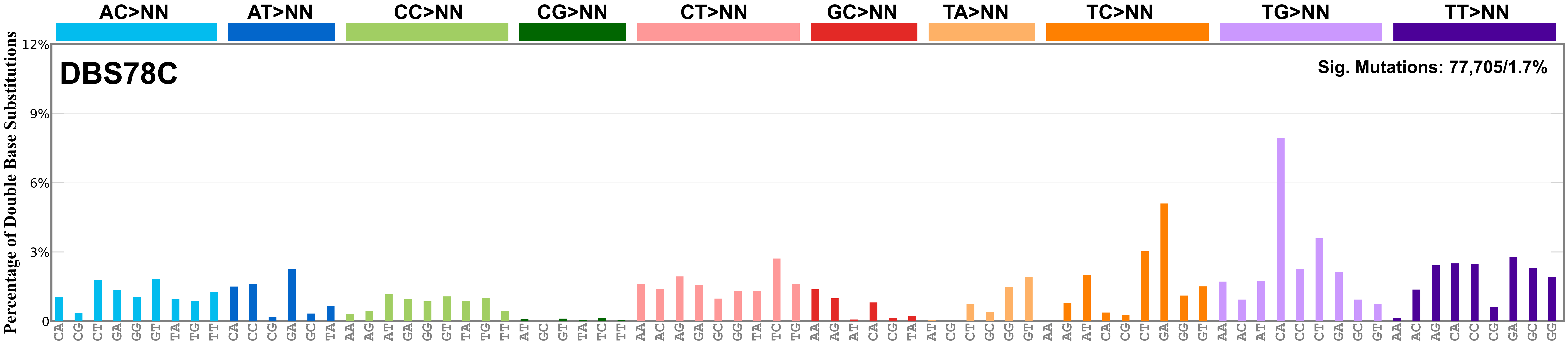

AC>NN
AT>NN
CC>NN
CG>NN
CT>NN
GC>NN
TA>NN
TC>NN
TG>NN
TT>NN
DBS78C
Sig. Mutations: 77,705/1.7%
Percentage of Double Base Substitutions
12%
9%
6%
3%
0
CA CG CT GA GG GT TA TG TT
CA CC CG GA GC TA
AA AG AT GA GG GT TA TG TT
AT GC GT TA TC TT
AA AC AG GA GC GG TA TC TG
AA AG AT CA CG TA
AT CG CT GC GG GT
AA AG AT CA CG CT GA GG GT
AA AC AT CA CC CT GA GC GT
AA AC AG CA CC CG GA GC GG

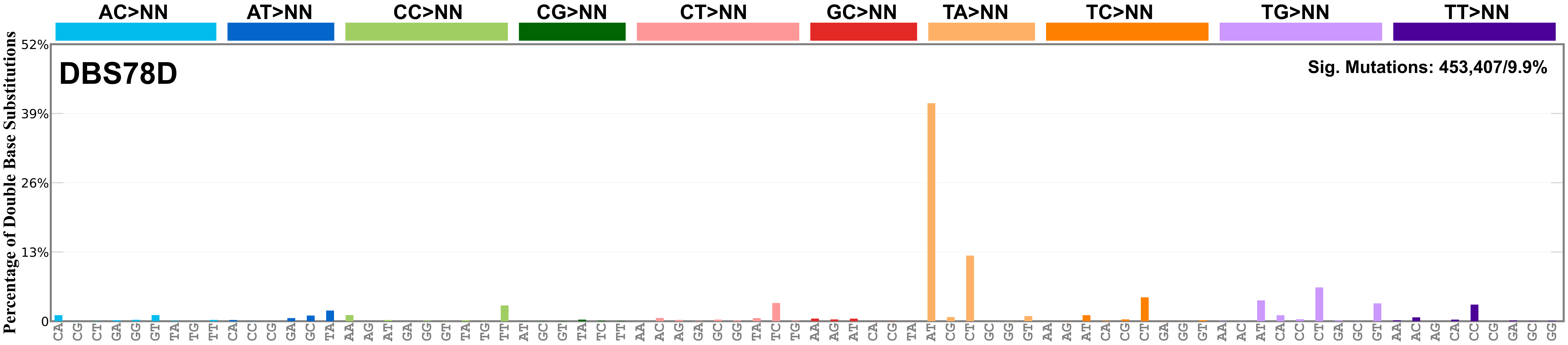

AC>NN
AT>NN
CC>NN
CG>NN
CT>NN
GC>NN
TA>NN
TC>NN
TG>NN
TT>NN
DBS78D
Sig. Mutations: 453,407/9.9%
Percentage of Double Base Substitutions
52%
39%
26%
13%
0
CA CG CT GA GG GT TA TG TT
CA CC CG GA GC TA
AA AG AT GA GG GT TA TG TT
AT GC GT TA TC TT
AA AC AG GA GC GG TA TC TG
AA AG AT CA CG TA
AT CG CT GC GG GT
AA AG AT CA CG CT GA GG GT
AA AC AT CA CC CT GA GC GT
AA AC AG CA CC CG GA GC GG

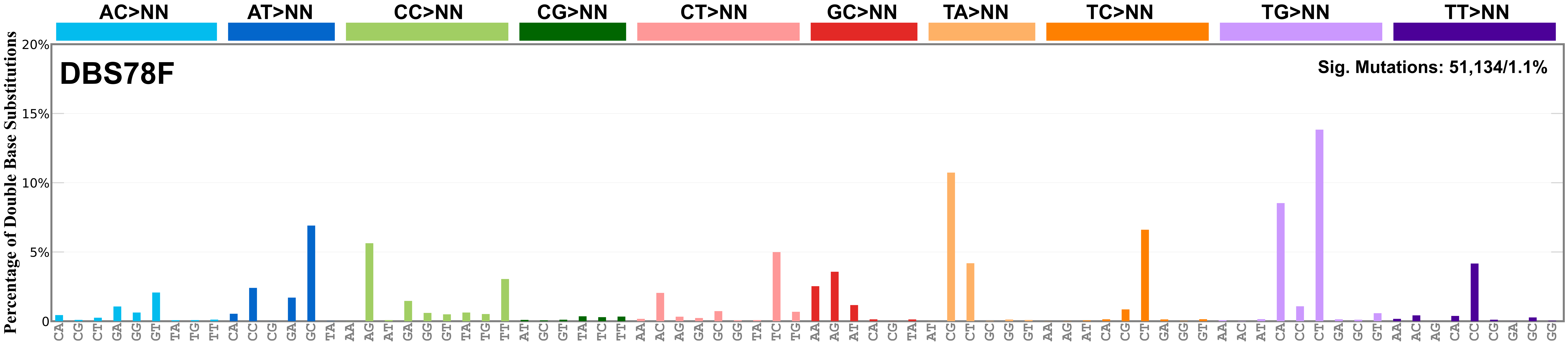

AC>NN
AT>NN
CC>NN
CG>NN
CT>NN
GC>NN
TA>NN
TC>NN
TG>NN
TT>NN
DBS78F
Sig. Mutations: 51,134/1.1%
Percentage of Double Base Substitutions
20%
15%
10%
5%
0
CA CG CT GA GG GT TA TG TT
CA CC CG GA GC TA
AA AG AT GA GG GT TA TG TT
AT GC GT TA TC TT
AA AC AG GA GC GG TA TC TG
AA AG AT CA CG TA
AT CG CT GC GG GT
AA AG AT CA CG CT GA GG GT
AA AC AT CA CC CT GA GC GT
AA AC AG CA CC CG GA GC GG

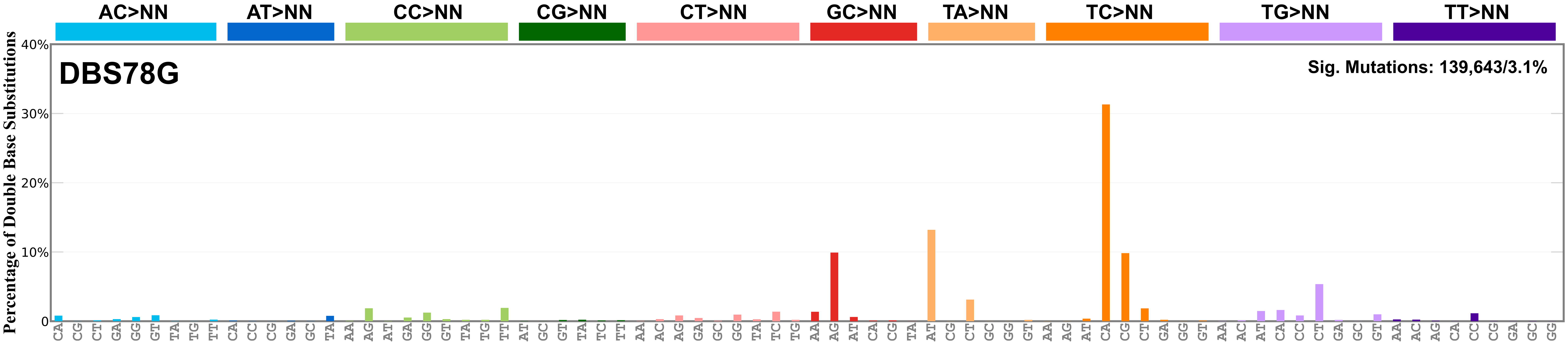

AC>NN
AT>NN
CC>NN
CG>NN
CT>NN
GC>NN
TA>NN
TC>NN
TG>NN
TT>NN
DBS78G
Sig. Mutations: 139,643/3.1%
Percentage of Double Base Substitutions
40%
30%
20%
10%
0
CA CG CT GA GG GT TA TG TT
CA CC CG GA GC TA
AA AG AT GA GG GT TA TG TT
AT GC GT TA TC TT
AA AC AG GA GC GG TA TC TG
AA AG AT CA CG TA
AT CG CT GC GG GT
AA AG AT CA CG CT GA GG GT
AA AC AT CA CC CT GA GC GT
AA AC AG CA CC CG GA GC GG

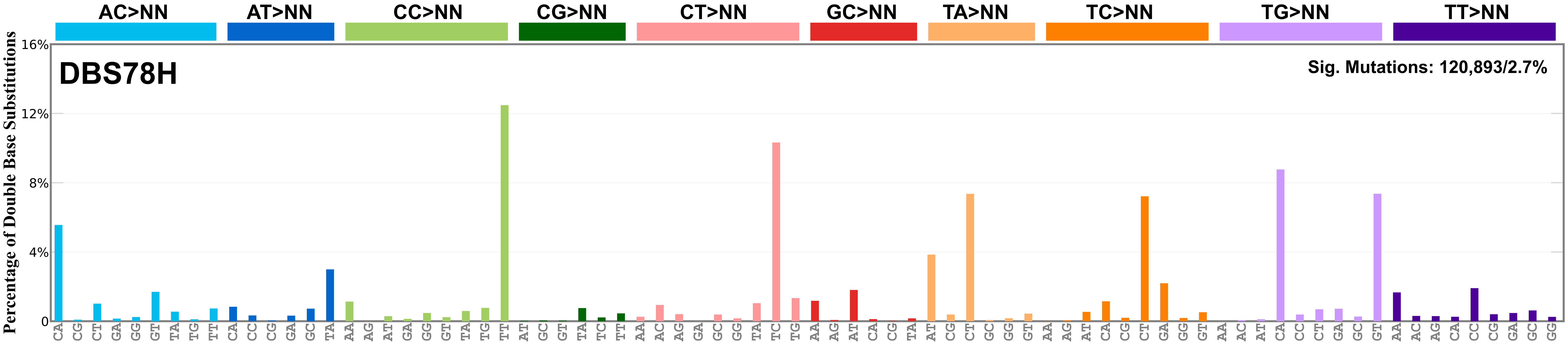

AC>NN AT>NN CC>NN CG>NN CT>NN GC>NN TA>NN TC>NN TG>NN TT>NN
DBS78H
Sig. Mutations: 120,893/2.7%
Percentage of Double Base Substitutions
16%
12%
8%
4%
0
CA CG CT GA GG GT TA TG TT
CA CC CG GA GC TA
AA AG AT GA GG GT TA TG TT
AT GC GT TA TC TT
AA AC AG GA GC GG TA TC TG
AA AG AT CA CG TA
AT CG CT GC GG GT
AA AG AT CA CG CT GA GG GT
AA AC AT CA CC CT GA GC GT
AA AC AG CA CC CG GA GC GG

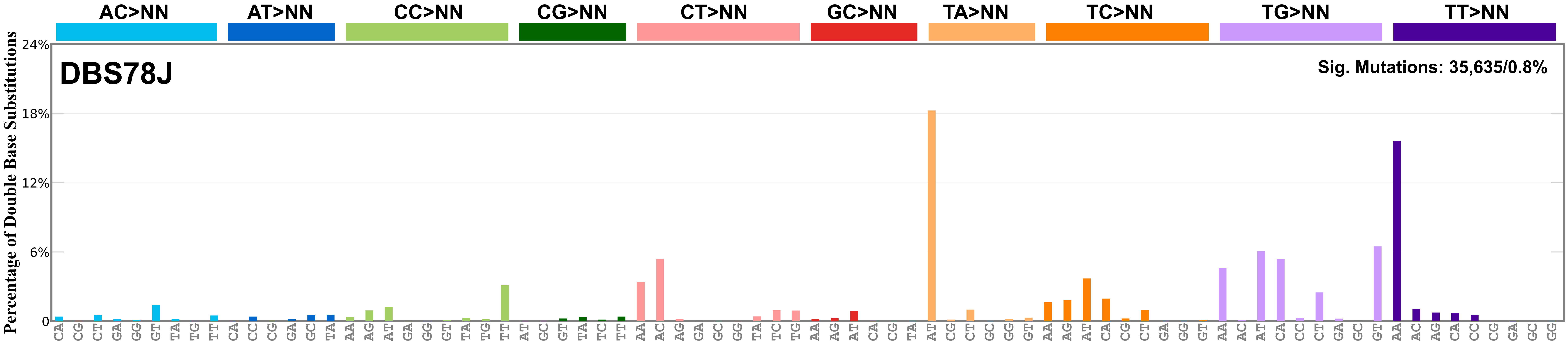

AC>NN
AT>NN
CC>NN
CG>NN
CT>NN
GC>NN
TA>NN
TC>NN
TG>NN
TT>NN
DBS78J
Sig. Mutations: 35,635/0.8%
Percentage of Double Base Substitutions
24%
18%
12%
6%
0
CA CG CT GA GG GT TA TG TT
CA CC CG GA GC TA
AA AG AT GA GG GT TA TG TT
AT GC GT TA TC TT
AA AC AG GA GC GG TA TC TG
AA AG AT CA CG TA
AT CG CT GC GG GT
AA AG AT CA CG CT GA GG GT
AA AC AT CA CC CT GA GC GT
AA AC AG CA CC CG GA GC GG
