## Additional File 5: DBS_78_plots_fitted for "Longitudinal cell-free DNA sequencing reveals persistent platinum mutational signatures in normal cells after chemotherapy and evidence of APOBEC mutagenesis"

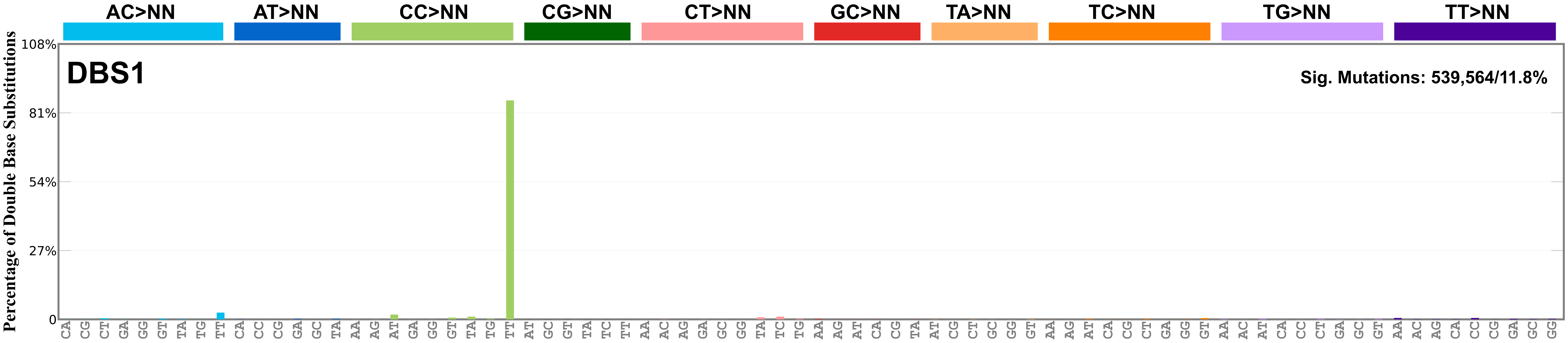

AC>NN
AT>NN
CC>NN
CG>NN
CT>NN
GC>NN
TA>NN
TC>NN
TG>NN
TT>NN
DBS1
Sig. Mutations: 539,564/11.8%
Percentage of Double Base Substitutions
108%
81%
54%
27%
0
CA CG CT GA GG GT TA TG TT
CA CC CG GA GC TA
AA AG AT GA GG GT TA TG TT
AT GC GT TA TC TT
AA AC AG GA GC GG TA TC TG
AA AG AT CA CG TA
AT CG CT GC GG GT
AA AG AT CA CG CT GA GG GT
AA AC AT CA CC CT GA GC GT
AA AC AG CA CC CG GA GC GG

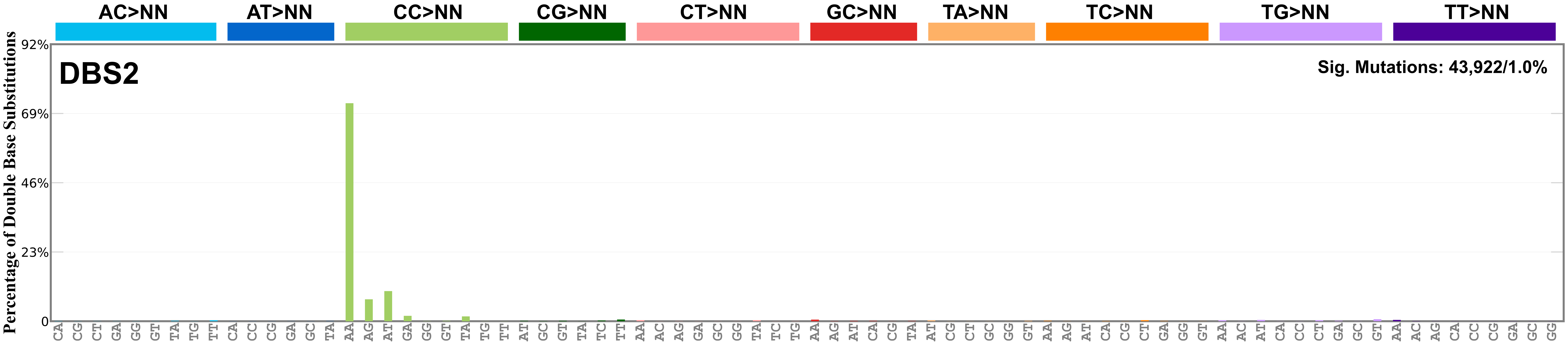

AC>NN
AT>NN
CC>NN
CG>NN
CT>NN
GC>NN
TA>NN
TC>NN
TG>NN
TT>NN
DBS2
Sig. Mutations: 43,922/1.0%
Percentage of Double Base Substitutions
92%
69%
46%
23%
0
CA CG CT GA GG GT TA TG TT
CA CC CG GA GC TA
AA AG AT GA GG GT TA TG TT
AT GC GT TA TC TT
AA AC AG GA GC GG TA TC TG
AA AG AT CA CG TA
AT CG CT GC GG GT
AA AG AT CA CG CT GA GG GT
AA AC AT CA CC CT GA GC GT
AA AC AG CA CC CG GA GC GG

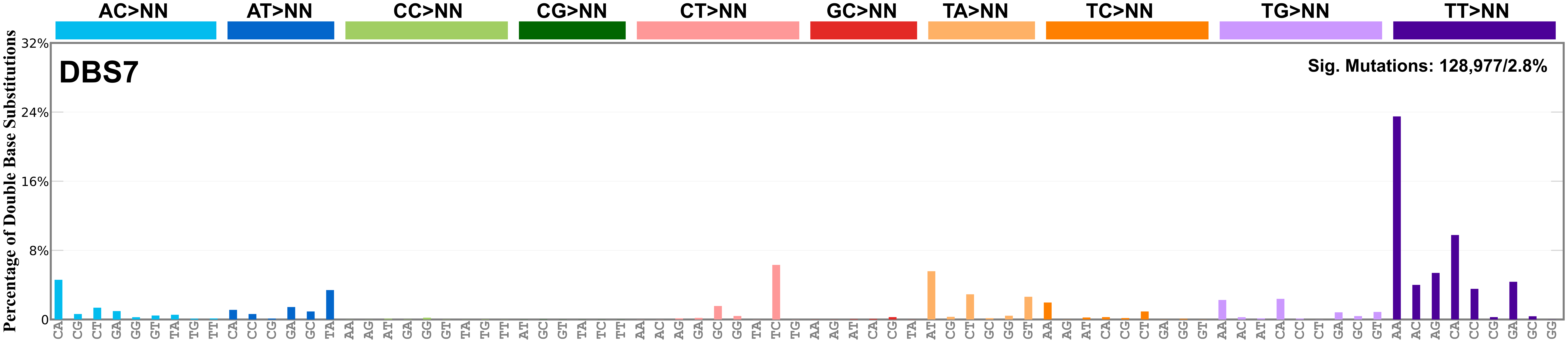

AC>NN
AT>NN
CC>NN
CG>NN
CT>NN
GC>NN
TA>NN
TC>NN
TG>NN
TT>NN
DBS7
Sig. Mutations: 128,977/2.8%
Percentage of Double Base Substitutions
32%
24%
16%
8%
0
CA CG CT GA GG GT TA TG TT
CA CC CG GA GC TA
AA AG AT GA GG GT TA TG TT
AT GC GT TA TC TT
AA AC AG GA GC GG TA TC TG
AA AG AT CA CG TA
AT CG CT GC GG GT
AA AG AT CA CG CT GA GG GT
AA AC AT CA CC CT GA GC GT
AA AC AG CA CC CG GA GC GG

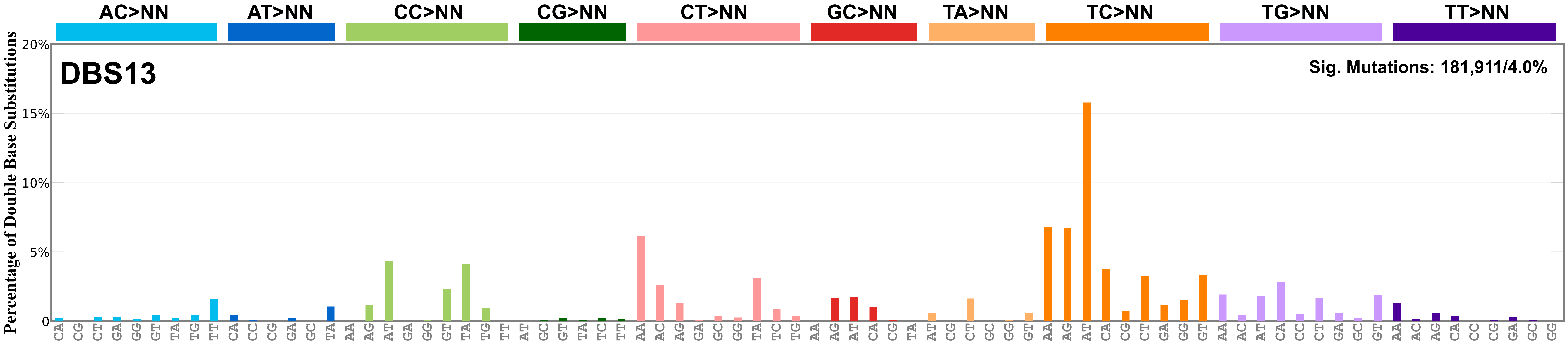

AC>NN
AT>NN
CC>NN
CG>NN
CT>NN
GC>NN
TA>NN
TC>NN
TG>NN
TT>NN
DBS13
Sig. Mutations: 181,911/4.0%
Percentage of Double Base Substitutions
20%
15%
10%
5%
0
CA CG CT GA GG GT TA TG TT
CA CC CG GA GC TA
AA AG AT GA GG GT TA TG TT
AT GC GT TA TC TT
AA AC AG GA GC GG TA TC TG
AA AG AT CA CG TA
AT CG CT GC GG GT
AA AG AT CA CG CT GA GG GT
AA AC AT CA CC CT GA GC GT
AA AC AG CA CC CG GA GC GG

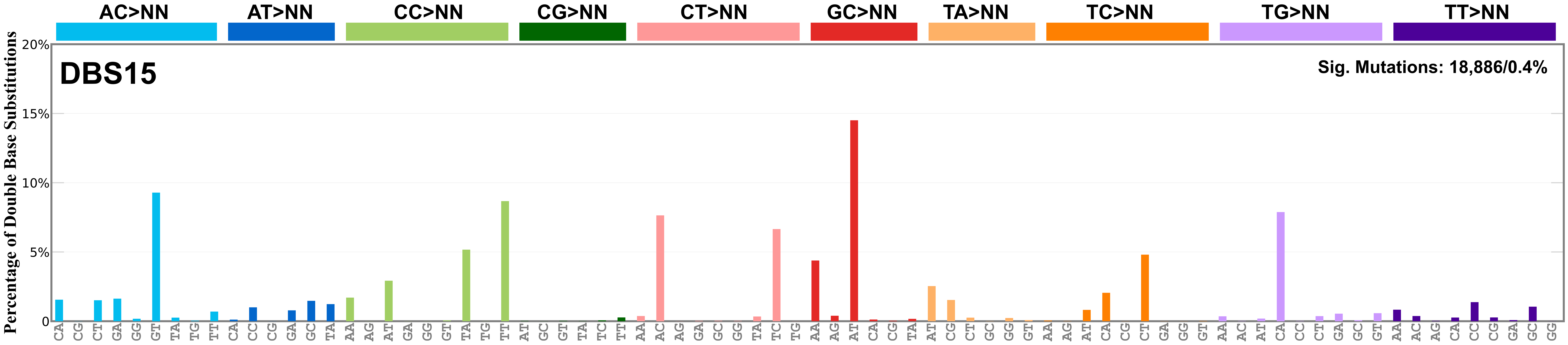

AC>NN
AT>NN
CC>NN
CG>NN
CT>NN
GC>NN
TA>NN
TC>NN
TG>NN
TT>NN
DBS15
Sig. Mutations: 18,886/0.4%
Percentage of Double Base Substitutions
20%
15%
10%
5%
0
CA CG CT GA GG GT TA TG TT
CA CC CG GA GC TA
AA AG AT GA GG GT TA TG TT
AT GC GT TA TC TT
AA AC AG GA GC GG TA TC TG
AA AG AT CA CG TA
AT CG CT GC GG GT
AA AG AT CA CG CT GA GG GT
AA AC AT CA CC CT GA GC GT
AA AC AG CA CC CG GA GC GG

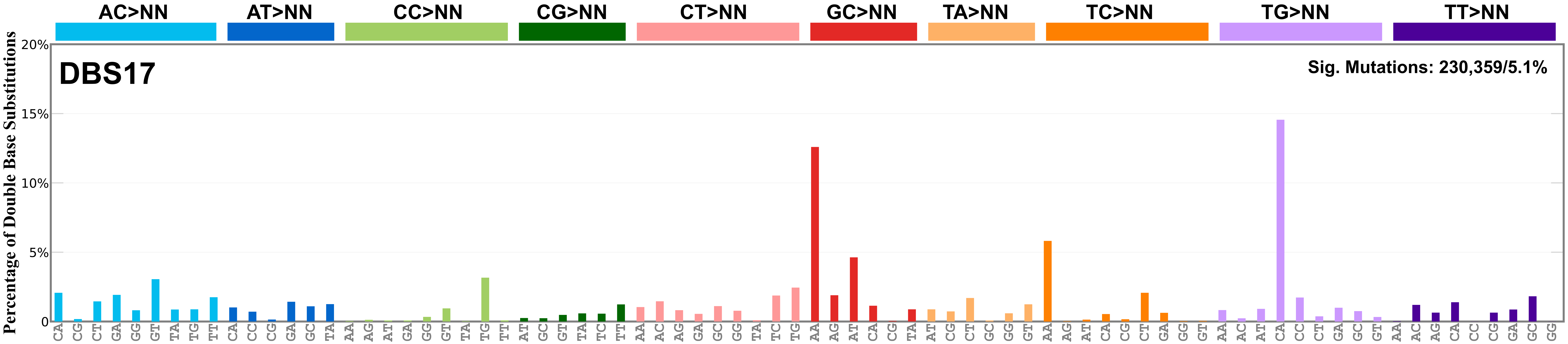

AC>NN
AT>NN
CC>NN
CG>NN
CT>NN
GC>NN
TA>NN
TC>NN
TG>NN
TT>NN
Percentage of Double Base Substitutions
20%
15%
10%
5%
0
DBS17
Sig. Mutations: 230,359/5.1%
CA CG CT GA GG GT TA TG TT
CA CC CG GA GC TA
AA AG AT GA GG GT TA TG TT
AT GC GT TA TC TT
AA AC AG GA GC GG TA TC TG
AA AG AT CA CG TA
AT CG CT GC GG GT
AA AG AT CA CG CT GA GG GT
AA AC AT CA CC CT GA GC GT
AA AC AG CA CC CG GA GC GG

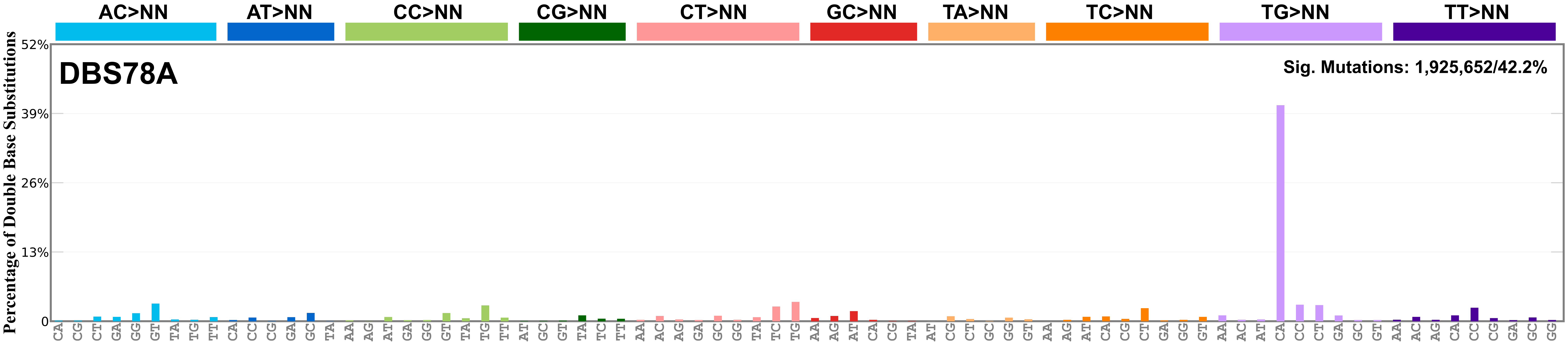

AC>NN
AT>NN
CC>NN
CG>NN
CT>NN
GC>NN
TA>NN
TC>NN
TG>NN
TT>NN
Percentage of Double Base Substitutions
52%
39%
26%
13%
0
DBS78A
Sig. Mutations: 1,925,652/42.2%
CA CG CT GA GG GT TA TG TT
CA CC CG GA GC TA
AA AG AT GA GG GT TA TG TT
AT GC GT TA TC TT
AA AC AG GA GC GG TA TC TG
AA AG AT CA CG TA
AT CG CT GC GG GT
AA AG AT CA CG CT GA GG GT
AA AC AT CA CC CT GA GC GT
AA AC AG CA CC CG GA GC GG

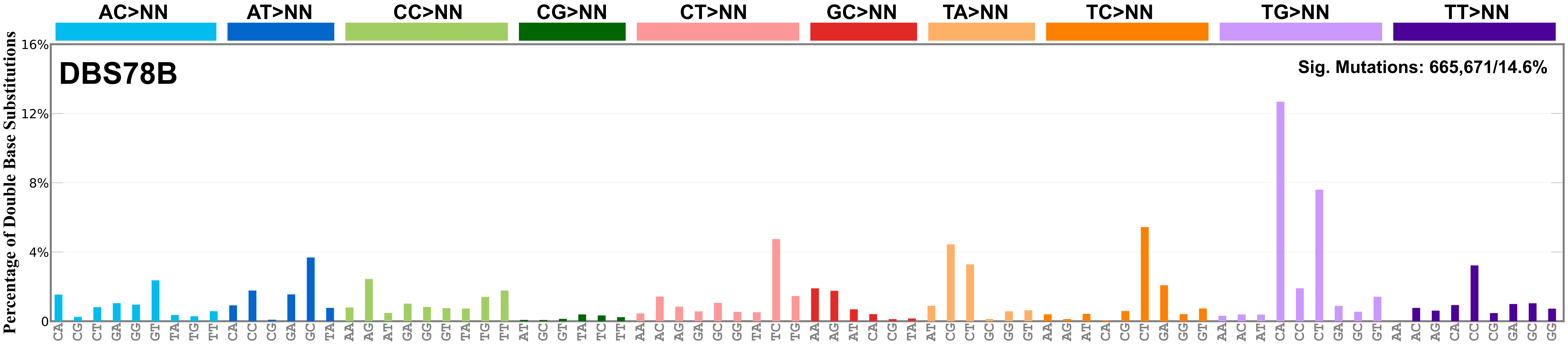

DBS78B
Sig. Mutations: 665,671/14.6%
Percentage of Double Base Substitutions
16%
12%
8%
4%
0
AC>NN
CA CG CT GA GG GT TA TG TT
AT>NN
CA CC CG GA GC TA
CC>NN
AA AG AT GA GG GT TA TG TT
CG>NN
AT GC GT TA TC TT
CT>NN
AA AC AG GA GC GG TA TC TG
GC>NN
AA AG AT CA CG TA
TA>NN
AT CG CT GC GG GT
TC>NN
AA AG AT CA CG CT GA GG GT
TG>NN
AA AC AT CA CC CT GA GC GT
TT>NN
AA AC AG CA CC CG GA GC GG

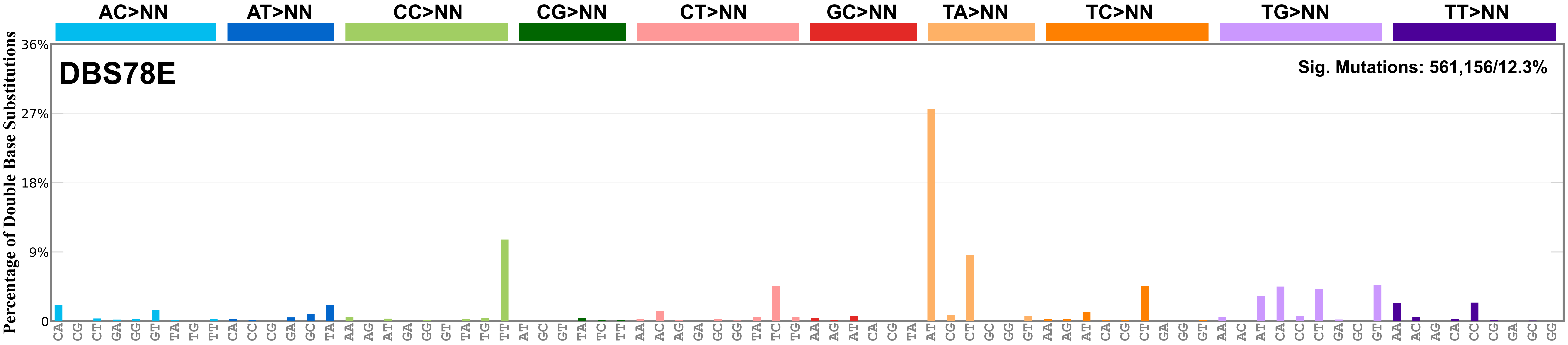

AC>NN
AT>NN
CC>NN
CG>NN
CT>NN
GC>NN
TA>NN
TC>NN
TG>NN
TT>NN
DBS78E
Sig. Mutations: 561,156/12.3%
Percentage of Double Base Substitutions
36%
27%
18%
9%
0
CA CG CT GA GG GT TA TG TT
CA CC CG GA GC TA
AA AG AT GA GG GT TA TG TT
AT GC GT TA TC TT
AA AC AG GA GC GG TA TC TG
AA AG AT CA CG TA
AT CG CT GC GG GT
AA AG AT CA CG CT GA GG GT
AA AC AT CA CC CT GA GC GT
AA AC AG CA CC CG GA GC GG

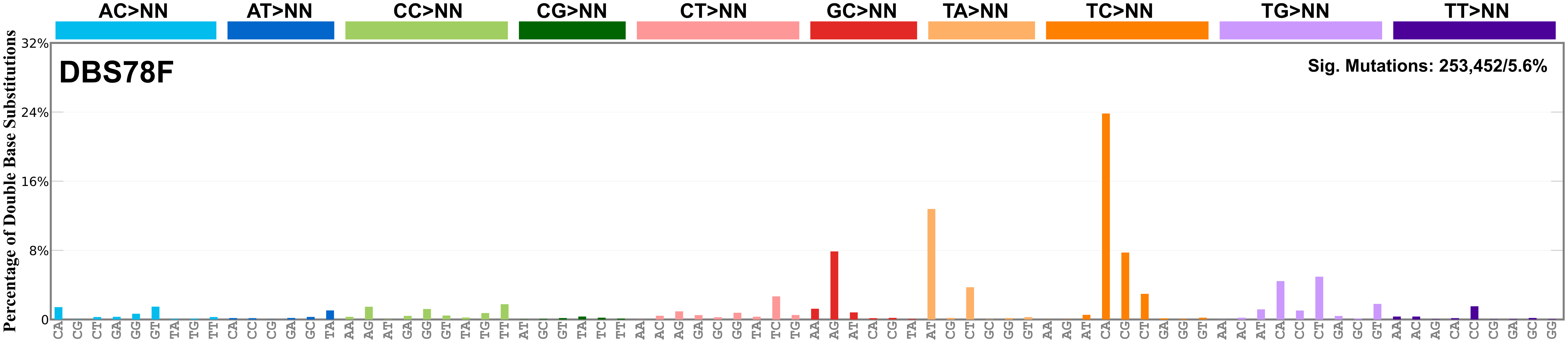

AC>NN
AT>NN
CC>NN
CG>NN
CT>NN
GC>NN
TA>NN
TC>NN
TG>NN
TT>NN
DBS78F
Sig. Mutations: 253,452/5.6%
Percentage of Double Base Substitutions
32%
24%
16%
8%
0
CA CG CT GA GG GT TA TG TT
CA CC CG GA GC TA
AA AG AT GA GG GT TA TG TT
AT GC GT TA TC TT
AA AC AG GA GC GG TA TC TG
AA AG AT CA CG TA
AT CG CT GC GG GT
AA AG AT CA CG CT GA GG GT
AA AC AT CA CC CT GA GC GT
AA AC AG CA CC CG GA GC GG

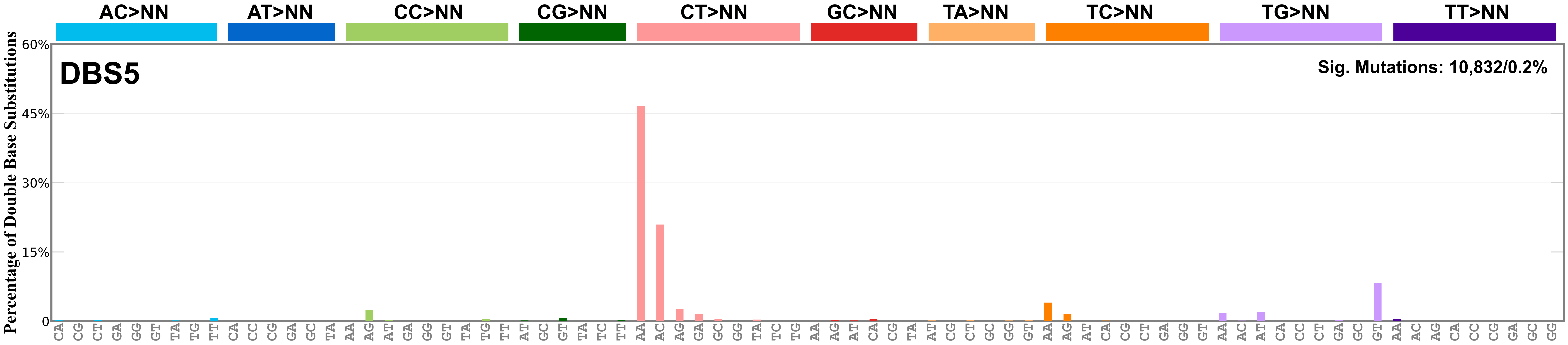

AC>NN
AT>NN
CC>NN
CG>NN
CT>NN
GC>NN
TA>NN
TC>NN
TG>NN
TT>NN
DBS5
Sig. Mutations: 10,832/0.2%
Percentage of Double Base Substitutions
60%
45%
30%
15%
0
CA CG CT GA GG GT TA TG TT
CA CC CG GA GC TA
AA AG AT GA GG GT TA TG TT
AT GC GT TA TC TT
AA AC AG GA GC GG TA TC TG
AA AG AT CA CG TA
AT CG CT GC GG GT
AA AG AT CA CG CT GA GG GT
AA AC AT CA CC CT GA GC GT
AA AC AG CA CC CG GA GC GG
